# Fragment-based design and synthesis guided by X-ray screening to identify new lead chemotypes inhibiting ERK2 protein kinase

**DOI:** 10.64898/2026.12.16.774529

**Authors:** Muriel Gelin, Eva Balentova, Yannick Bessin, Frédéric Allemand, Aurélie Fournet, Clément Geoffroy, Charline Duquenne, Loic Matthieu, Roser Buscà, Phillippe Lenormand, Sonia Cantel, Cédric Boriès, Jean-François Guichou

**Affiliations:** Centre de Biologie Structurale (CBS), University of Montpellier, CNRS UMR 5048, INSERM U1054, Montpellier, France; Institut des Biomolécules Max Mousseron IBMM, Université de Montpellier, CNRS, ENSCM, 34293 Montpellier, France; AGV Discovery, Parc Agropolis II, 2196 Bd de la Lironde Bât 2, 34980 Montferrier-sur-Lez Montpellier, France; Université Côte d’Azur (UCA), CNRS UMR 7284 and INSERM U 1081, Institute for Research on Cancer and Aging Nice (IRCAN), 28 Avenue de Valombrose, 06107 Nice, France; Centre Antoine Lacassagne, Nice, France

**Keywords:** ERK kinase 2, inhibitor, fragment screening, azaindole

## Abstract

Fragment-based drug discovery (FBDD) is a method for the identification of efficient starting points for drug discovery programs. X-ray fragment screening has emerged with the gain in data collection and treatment for x-ray crystallography at the different synchrotron worldwide. Herein, we describe the screening of fragment library against extracellular signal-regulated kinase 2 (ERK2) using protein x-ray crystallography. Fragments hits were optimized in potent adenosine triphosphate (ATP) binding pocket with IC50 in the nanomolar range.

## 1. Introduction

Activation of the Ras-RAF-MEK-ERK signaling pathway is one of the major mechanisms driving tumor growth, occurring through activating mutations in upstream growth factor receptors, in the GTPase Ras, or in RAF kinases^i^. The successful development of inhibitors of BRAF and MEK1/2 kinases has led to effective treatment particularly of melanomas whose tumor growth is driven by activating mutations in BRAF such as V600E^ii^. Despite these successes, resistance often emerges after several months leading to increased signaling through ERK1/2^iii,iv^. The ERK1/2 kinases hence form a particularly important node in the signaling pathway and are subject to tight regulation through negative feedback mechanisms including direct inhibitory phosphorylation of upstream pathways proteins and upregulation of expression of MAP kinase phosphatases (DUSPs)^v^.

Anticancer drugs targeting the MAPK pathway have shown promising success, including inhibitors of B-Raf protooncogene (BRAF) and mitogen activated protein kinase (MEK) which are approved for mutant BRAF melanomas^vi,vii^. However, the breadth and duration of efficacy of these agents are limited through both innate and drug-induced resistance mechanisms that release negative feedback loops to increase activation of ERK1/2^viii^.This has provided strong motivation to seek selective ERK1/2 inhibitors which might show improved efficacy alone or in combination with agents targeting other pathway components.

During the last years, there is the development of different ERK1/2 inhibitors with promising preclinical efficacy and they have been progressed into clinical trials. As example (Figure 1) include ulixertinib (BVD-523, **1**)^ix^, ravoxertinib (GDC-0994)^x^, and beroterkid (ASTX029)^xi^. All these compounds have a scaffold 2-amino-pyridine or 2-amino-pyrimidine to bind in the hinge region of ERK1/2 (residue ASP104 to MET106), except MK-8353 which possess a benzopyrazole motif^xii^. Based on this observation, we decide to screen by X-ray crystallography different scaffold supposed to bind in the hinge of protein kinase. This screen is the basis for the design of potent ERK1/2 inhibitors with different chemical architecture that had reached clinical trials. In this paper, we show the FBDD strategy to optimize fragment into potent ERK2 inhibitors at the nanomolar level.

**Figure 1.**
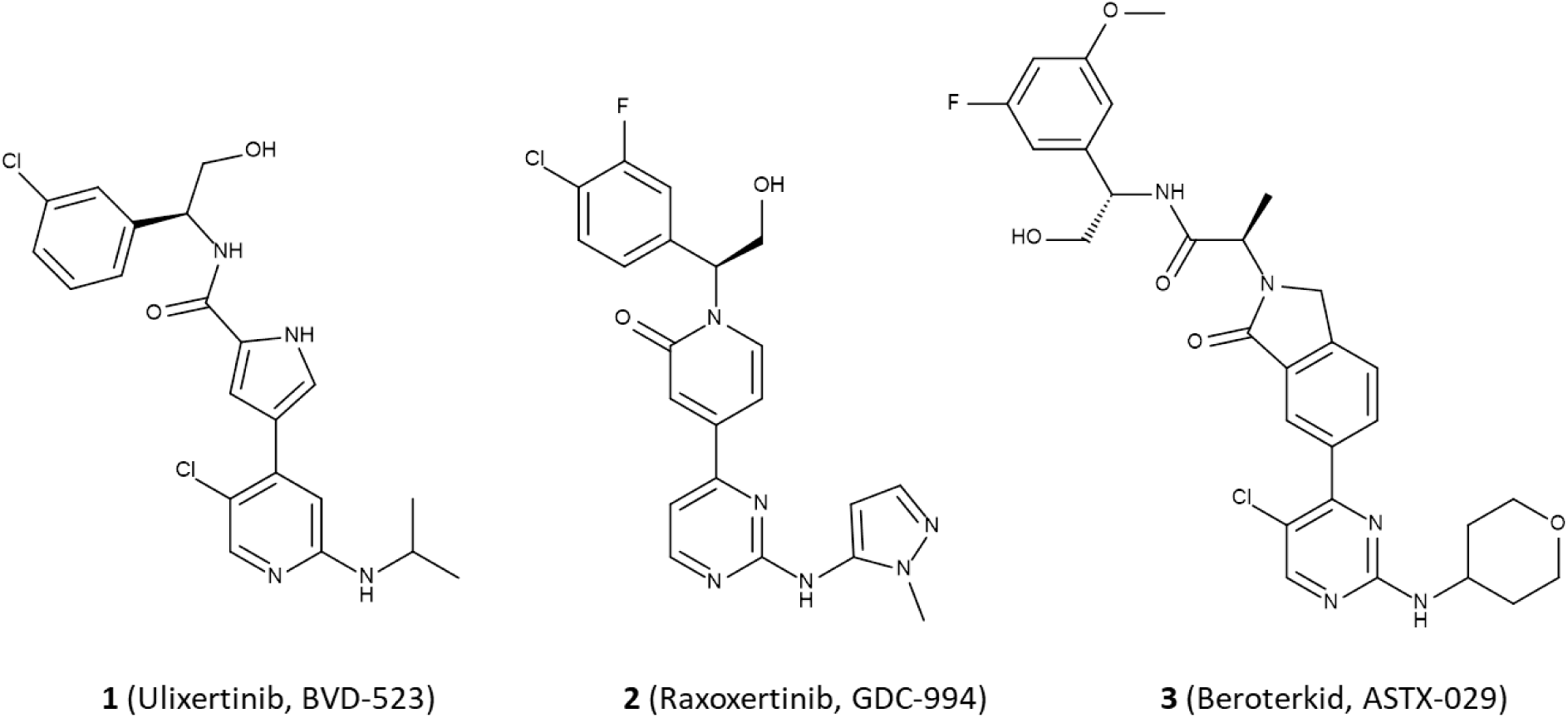
Example of ERK1/2 inhibitors had reached clinical trials.

## 2. Results

### 2.1 Fragment screening

Previously, we have developed robust crystals of ERK2^xiii^ which are well adapted to perform soaking experiment and support high concentration of DMSO (10%). The packing of theses crystals allows compounds to diffuse in the ATP pocket of ERK2. We design a library of 167 fragments (Supp. FigureS1) containing different scaffold that should interact with the hinge of ERK2. X-ray crystallography screening identified 14 fragments (Figure 2A). Structural analysis was performed and showing low chemical diversity. Scaffold containing 2-amino-pyridine was obtained (compounds F76, F328 and F35) which confirm the quality of our screen to identify fragment that could be optimize in lead compounds (Ulixertinib, Fig1.). All fragments hits bounds within the ATP-binding site of ERK2 and made between two to three hydrogen bonds with the residues of the hinge Asp104 and Met106 (Fig2B and Supp. Fig2). 7-azaindole was found to be hits in our screen (compounds F758, F168 and F761). This chemical motif was not described for ERK inhibitor to our knowledge and possess good chemical vector to be optimize in a potent inhibitor of human protein kinase, as an example vemurafenib (B-RAF inhibitor FDA approved^xiv^). Among the 14 fragment hits, the final selection of 7-azaindole compounds for subsequent compound optimization was based on a number of criteria, including their ability to access key regions, their synthetic tractability and the chemical novelty as ERK1/2 inhibitors.

**Figure 2.**
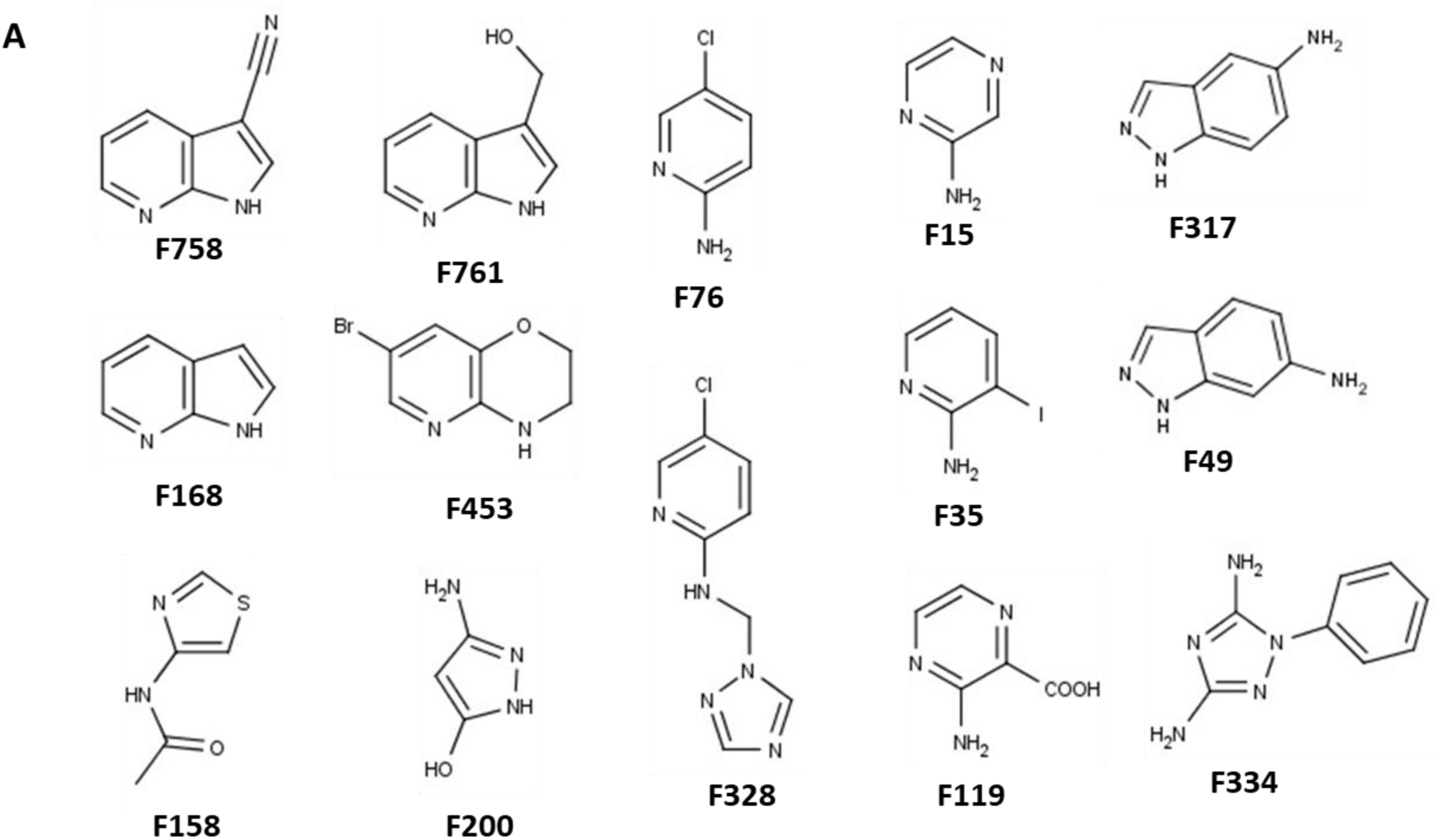
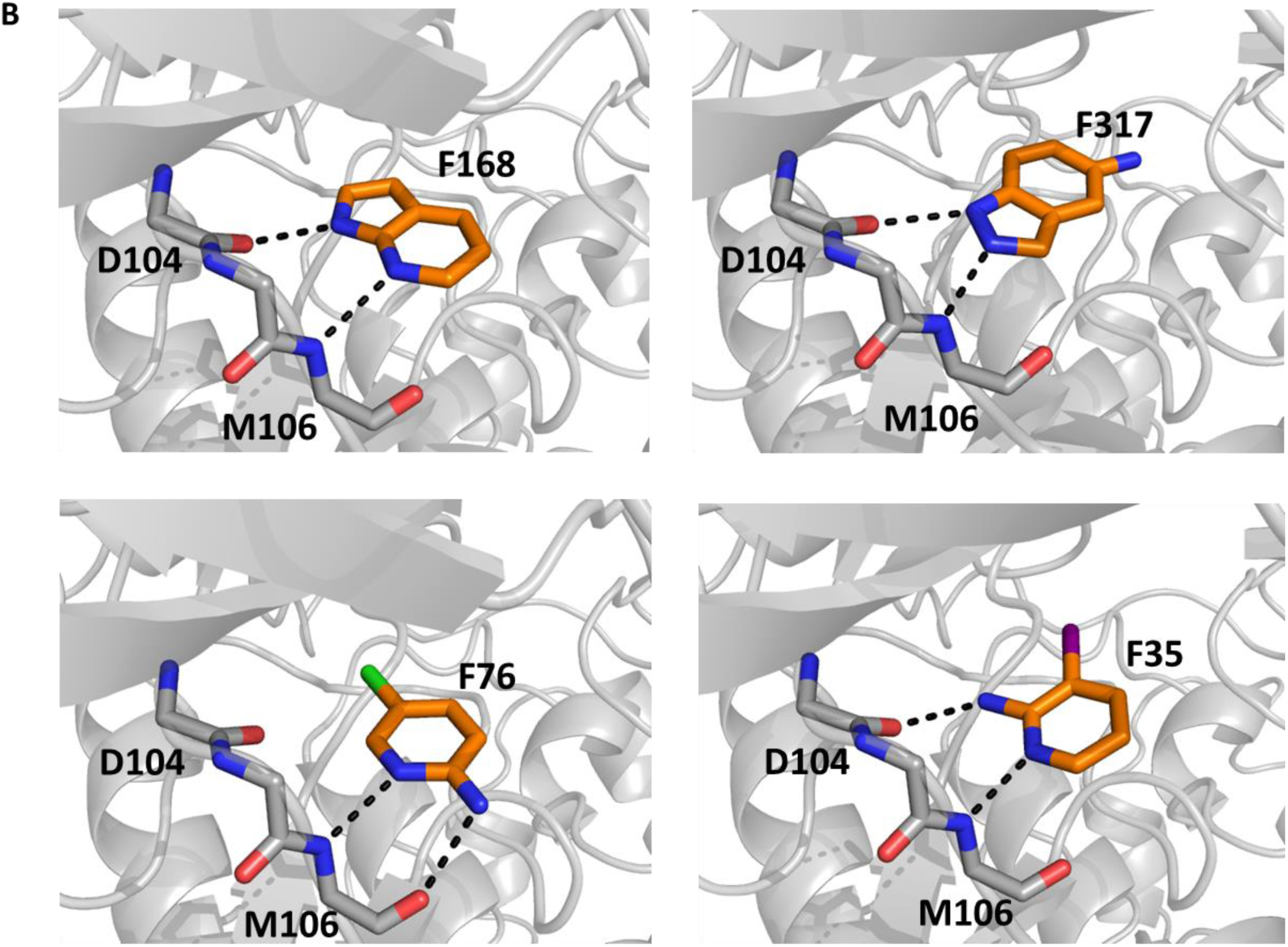
(a) Structure of fragment hits (b) Example of fragments within the ATP-binding site of ERK2 showing the hydrogen bonding in black dash with the residues of the hinge Asp104 and Met106. Residues and fragments are colored by element (C: light gray and orange respectively, O red, N, blue, Cl green, I purple). ERK2 is shown in grey cartoon representation. Figure was rendered using PyMOL Molecular Graphics System.

### 2.2 First round of fragment optimization

First, we explore the chemical space around hit F168 to study the effect of introducing a substituent at positions 3, 4 or 5 of the 7-azaindole. Based on the design using modelling tools (TOME3 servers (ref)), modifying position 3 could enable interaction with the gatekeeper residue Q103 (Fig. 3A). We decided to introduce a pyrazole, phenyl and amide substituent at this position (compounds XX, Table 1). At positions 4 and 5, we decided to add an aromatic group (compounds 4–9, Table 1). Compounds **4–11** were synthesized via a Suzuki reaction, starting from commercially available 4- or 5-bromo-7-azaindole or 3-iodo-7-azaindole (Schemes 1 and 2). Amide analogues were obtained via EDC/HOBt activation of 3-carboxylic-7-azaindole, followed by a reaction with an amine to produce compounds 12 and 13 (Scheme 2). Pyrazole molecules **20** and **21** were synthesised via a four-step process (Scheme 2). We started with commercially available analogues of 7-azaindole, which we subjected to tosyl protection under strong basic conditions to give compounds **14** and **15**. The reaction of the ketone moiety in the presence of DMF-DMA at 110 °C afforded the dimethylaminopropenone analogues **16–17**, which can react with hydrazine to produce the pyrazole derivatives **18–19**. Finally, tosyl deprotection using cesium carbonate afforded the final compounds **20** and **21**.

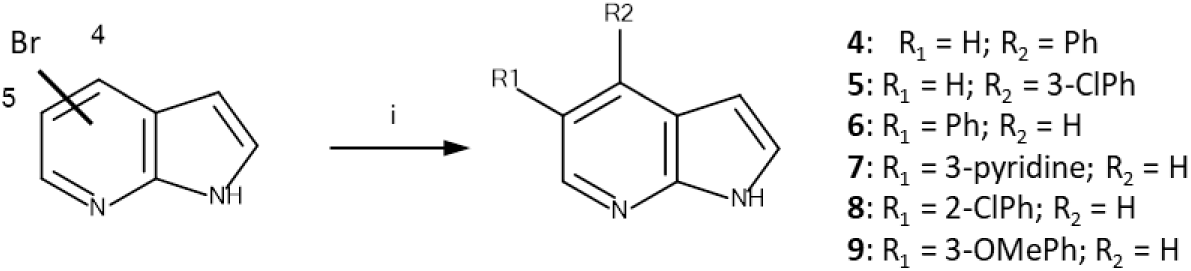

**Scheme 1. Synthesis of compounds 4-9:** ^α^Reagents and conditions: (i) arylboronic acid, PdCl_2_(PPh_3_)_2,_ K_2_CO_3_, dioxane/H_2_O, 130°C, MW, 2h.

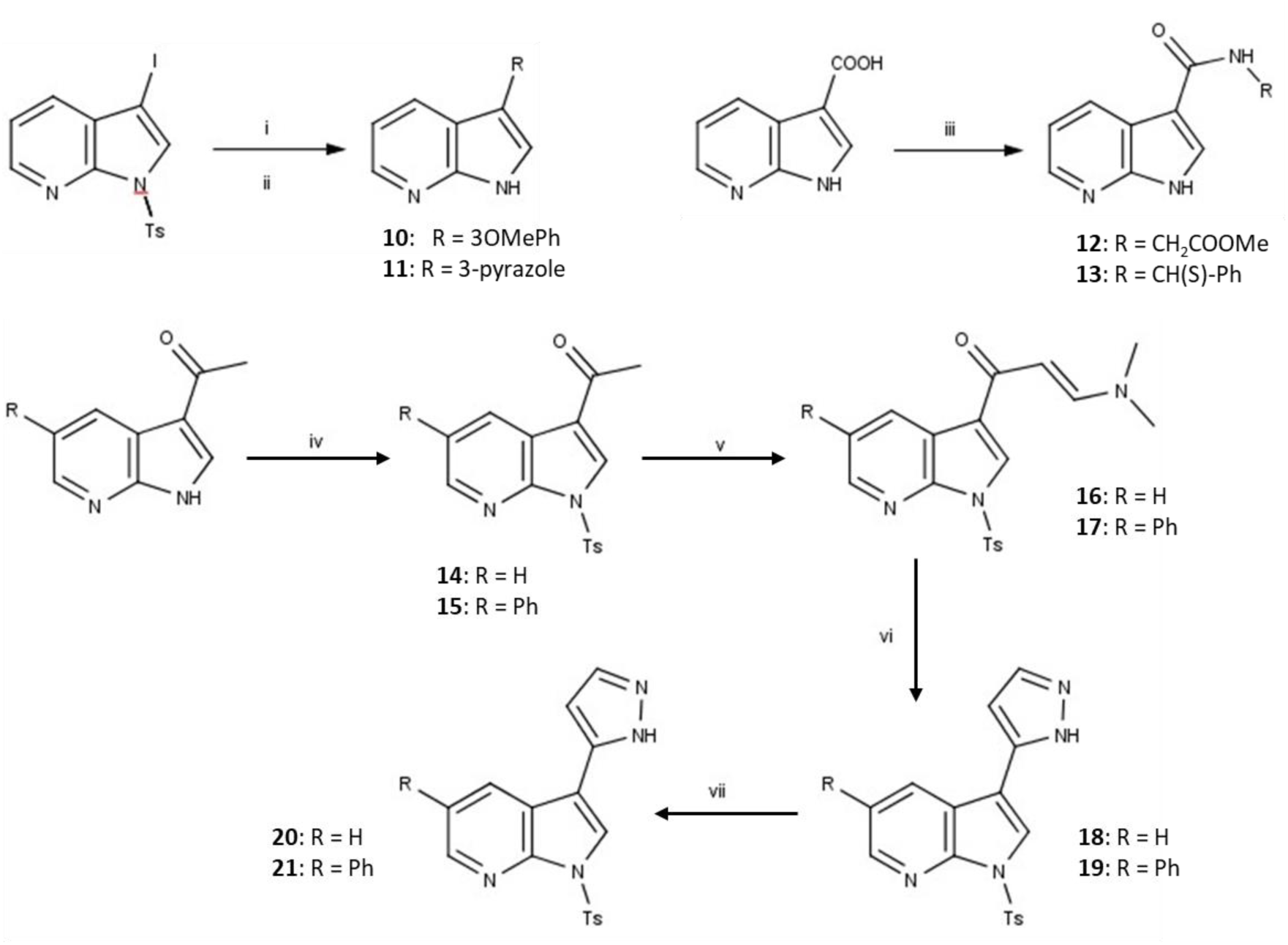

**Scheme 2. Synthesis of Compounds 10-13 and 20-21** ^a^Reagents and conditions: (i) arylboronic acid, Pd(PPh_3_)_2_Cl_2_, 2M Na_2_CO_3_, DME/EOH 2:1, MW, 100°C, 2h. (ii) Cs_2_CO_3_, THF/MeOH 2:1, 2h at RT. (iii) HOBt, EDC, DIEA, NH_2_-R, DMF, RT, 16h. (iv) pTsCl, Bu_4_NHSO_4,_ 6N NaOH, DCM, RT, 1h. (v) DMF-DMA, DMF, 110°C, 8h. (vi) N_2_H_4_. H_2_O, EtOH, MW, 180°C, 45min. (vii) Cs_2_CO_3_, THF/MeOH 2:1, 2h, RT.

To identify the key structural features that drive potency, all new fragment analogues were tested for their ability to inhibit ERK2 (see Table 1). Introducing an aromatic ring at position 4 (compounds 4 and 5) did not improve the potency of fragment F168; however, at position 5, this modification positively impacted ERK2 inhibition, achieving 48%, 44% and 46% inhibition at a concentration of 100 µM for compounds **6**, **7** and **9**, respectively. Nevertheless, growing the structure at position 3 leaded to different effects: phenyl or linear amide groups (compounds 11-13) did not improve the activity of fragment F168, but the integration of a pyrazole moiety (compounds **10** and **20**) allowed an inhibition at 53% and 42%, respectively, suggesting that the presence of the nitrogen may lead to an additional and efficient proximal interaction.

**Table 1.** ERK2 inhitory activities of compounds **4-13**, **20-21**.

| Compound | R<sub>1</sub> | R<sub>2</sub> | R<sub>3</sub> | ERK2<br>% inhibition<sup>a</sup> | LE<sup>b</sup> |
|---|---|---|---|---|---|
| **4** | H | Ph | H | 14 |  |
| **5** | H | 3Cl-Ph | H | 5 |  |
| **6** | Ph | H | H | 48 | <0.36 |
| **7** | 3-pyridinyl | H | H | 44 | <0.36 |
| **8** | 2-Cl-Ph | H | H | 19 |  |
| **9** | 3-OMe-Ph | H | H | 46 | <0.34 |
| **10** | H | H |  | 53 | <0.38 |
| **11** | H | H | 3-OMe-Ph | 7 |  |
| **12** | H | H | CONHCH<sub>2</sub>CO<sub>2</sub>Me | 8 |  |
| **13** | H | H | CONHCH(S)Ph | 7 |  |
| **20** | H | H |  | 42 | <0.38 |
| **21** | Ph | H |  | 100<br>(3.97 µM<sup>c</sup>) |  |

<sup>a</sup> Inhibition values were obtain at 100 µM and represent the mean value of two independent measurements (N=2).
<sup>b</sup> LE for analogues with measurable inhibition are presented.
<sup>C</sup> IC<sub>50</sub> value was calculated from dose-response inhibition curves and represent the mean value of two independent measurements (N=2).

We then determined the X-ray crystal structures of the complexes formed with compounds **6** and **20** (Figure 3b–c). As revealed by molecular modelling, the pyrazole moiety of the compound **20** plays a crucial role. It indeed forms a hydrogen bond with Gln103, while the phenyl ring of compound **6** stacks with β-sheet 6 (Fig. 3b–c).

All these results prompted us to design compound **21**, merged from compounds **6** and **20**. Molecule **21** was synthesized in four steps, similar to compound **20** (Scheme 2). This design allowed us to obtain an inhibitor with an IC₅₀ in the micromolar range (3.97 µM; Table 1), representing a 25-fold improvement. We solved the compound **21** complex using X-ray crystallography and demonstrated that this compound retained the key interactions of compounds **6** and **20** with the ATP site of ERK2 (Figure 3d).

**Figure 3.**
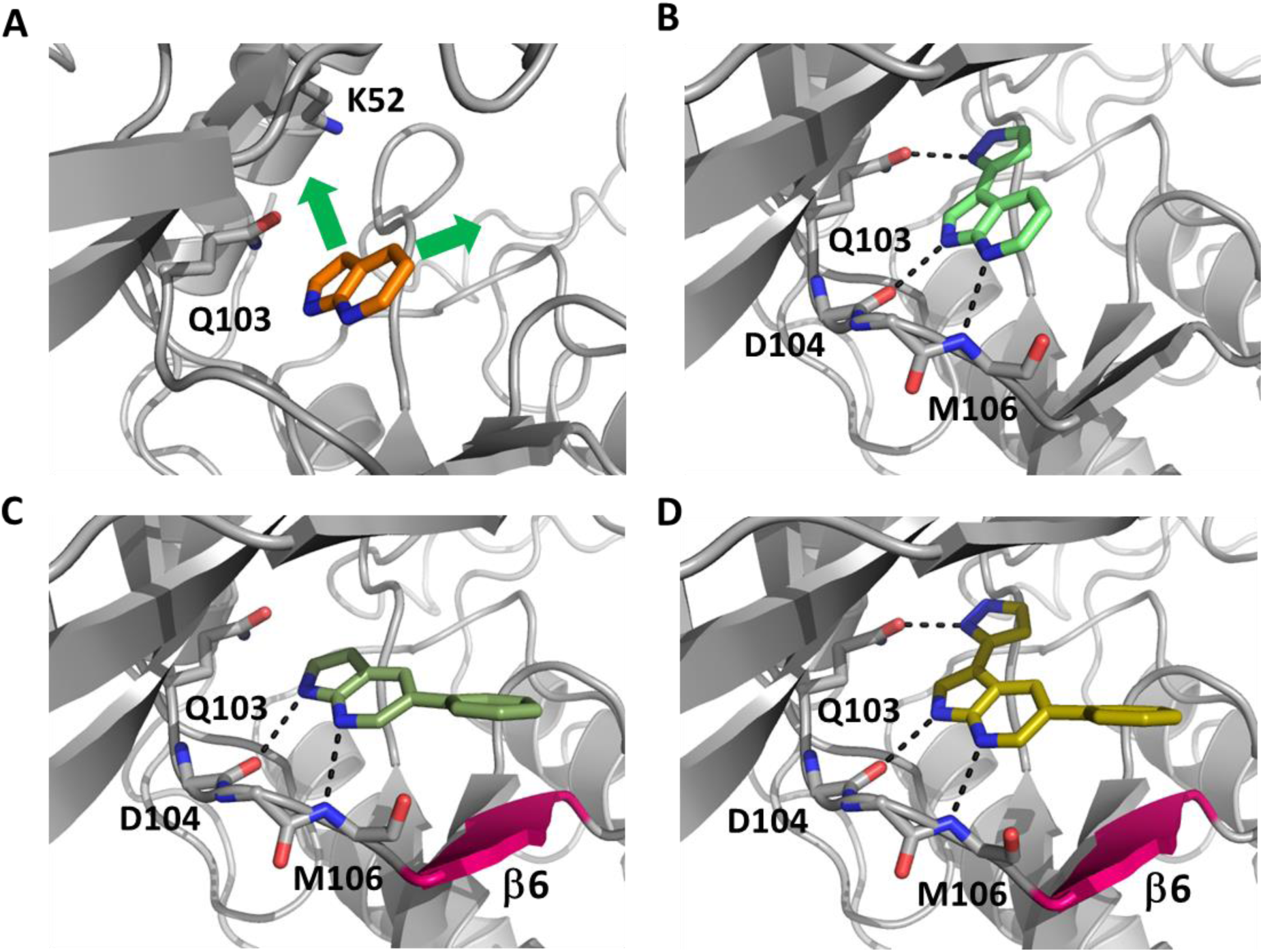
(a) Chemical vector for optimization of fragment F168 (b) Compound **20** within the ATP-binding site of ERK2 (c) Compound **6** within the ATP-binding site of ERK2 (d) Compound **21** within the ATP-binding site of ERK. In all panels, the hydrogen bonding is show in black dash with the residues of the hinge Asp104 and Met106 and gatekeeper Gln103. □eta sheet 6 is color in pink. Residues and compounds **20**, **6** and **21** are colored by element (C: light gray, light green, chartreuse and limon respectively, O red, N, blue). ERK2 is shown in grey cartoon representation. Figure was rendered using PyMOL Molecular Graphics System.

### 2.3 Second round of compound optimization

#### 2.3.1 Design and synthesis of analogues of **21**

On the one hand, we aimed to explore the chemical space around the phenyl group of compound **21** by introducing an alcohol group in the meta or para position (compounds **26–28**, see Table 2). On the other hand, based on the last modelling study, we introduced linear moieties offering different polarities (alkylamine, an acetamide or a sulfonamide group) onto the pyrazole motif (compounds **31–37** and **41**, Table 2). We also combined both modifications (compounds **42-51** and **53-59**, Table 2). Compounds **26–28** (Scheme 3) were prepared through the same process as described in Scheme 2.

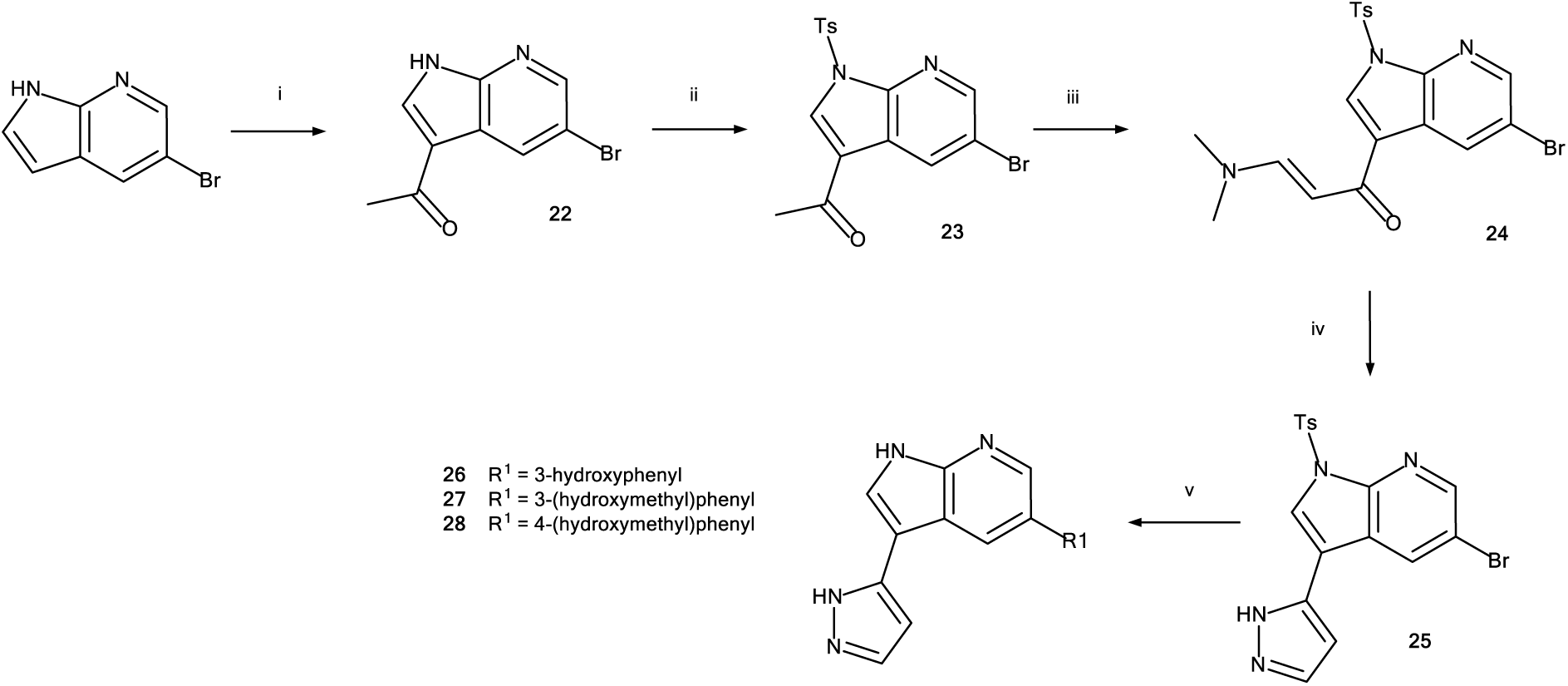

**Scheme 3. Synthesis of compounds 26-28**: ^a^Reagents and conditions: (i) AcCl, AlCl_3_, DCM, rt, overnight; (ii) TsCl, NaH, DMF, rt, overnight; (iii) DMF DMA, 100°C, overnight; (iv) hydrazine monohydrate, EtOH, 150°C, MW, 1 h; (v) arylboronic acid, PdCl_2_(PPh_3_)_2,_ Na_2_CO_3_ 2N, MeCN, 150°C, MW, 20 min.

In an attempt to reduce the number of synthetic steps, thereby improving atom economy, we developed a synthetic pathway with no protection on the 7-azaindole scaffold (Schemes 4 and 5). The compounds **31-35**, **42-51** and **53-59**, modified in the pyrazole ring, could be obtained via a 5- or 6-step synthesis (Schemes 4 and 5). Compounds **29** and **38** were prepared via a Suzuki reaction starting from commercial 5-bromo-7-azaindole. Acylation of the 3-position of the 7-azaindole under Friedel–Crafts conditions was followed by reaction with cyanide on the chloroacetyl derivative, and finally cyclisized using hydrazine to produce the amino pyrazoles **30** and **39**. These amines could react with acyl chloride or sulfonyl chloride to produce amide (**31-35** and **42-51**) or sulfonamide (**41**) analogues, respectively. Alternatively, under reductive amination conditions, we could generate easily alkylamine derivatives (**36-37** and **40**). The resulting amine derivative **39** readily reacted with chloroacetyl chloride to afford compound **52**, enabling efficient subsequent nucleophilic substitution under microwave activation to obtain compounds **53-59**.

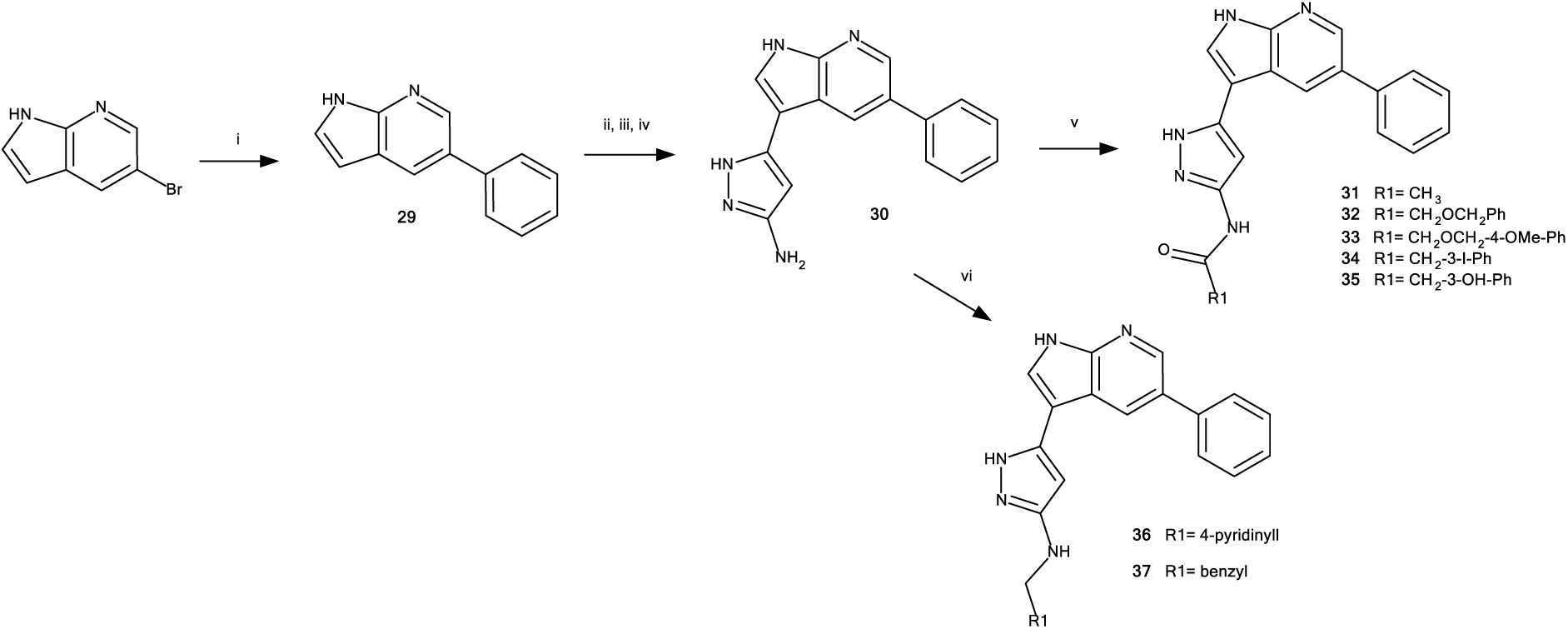

**Scheme 4. Synthesis of compounds 31-37**: ^a^Reagents and conditions: (i) phenylboronic acid, PdCl_2_(PPh_3_)_2_, Na_2_CO_3_ 2N, MeCN, 150°C, MW, 90 min; (ii) chloroacetyl chloride, AlCl_3_, DCM, 0°C to rt, 4 h; (iii) NaCN, DMF, 0°C, 1 h; (iv) hydrazine monohydrate, EtOH, 150°C, MW, 4 h; (v) acyl chloride, DIEA, DMF, rt, 1 h; (vi) aldehyde, NaBH_3_CN, MeOH, AcOH, rt, overnight. R ibviubriv

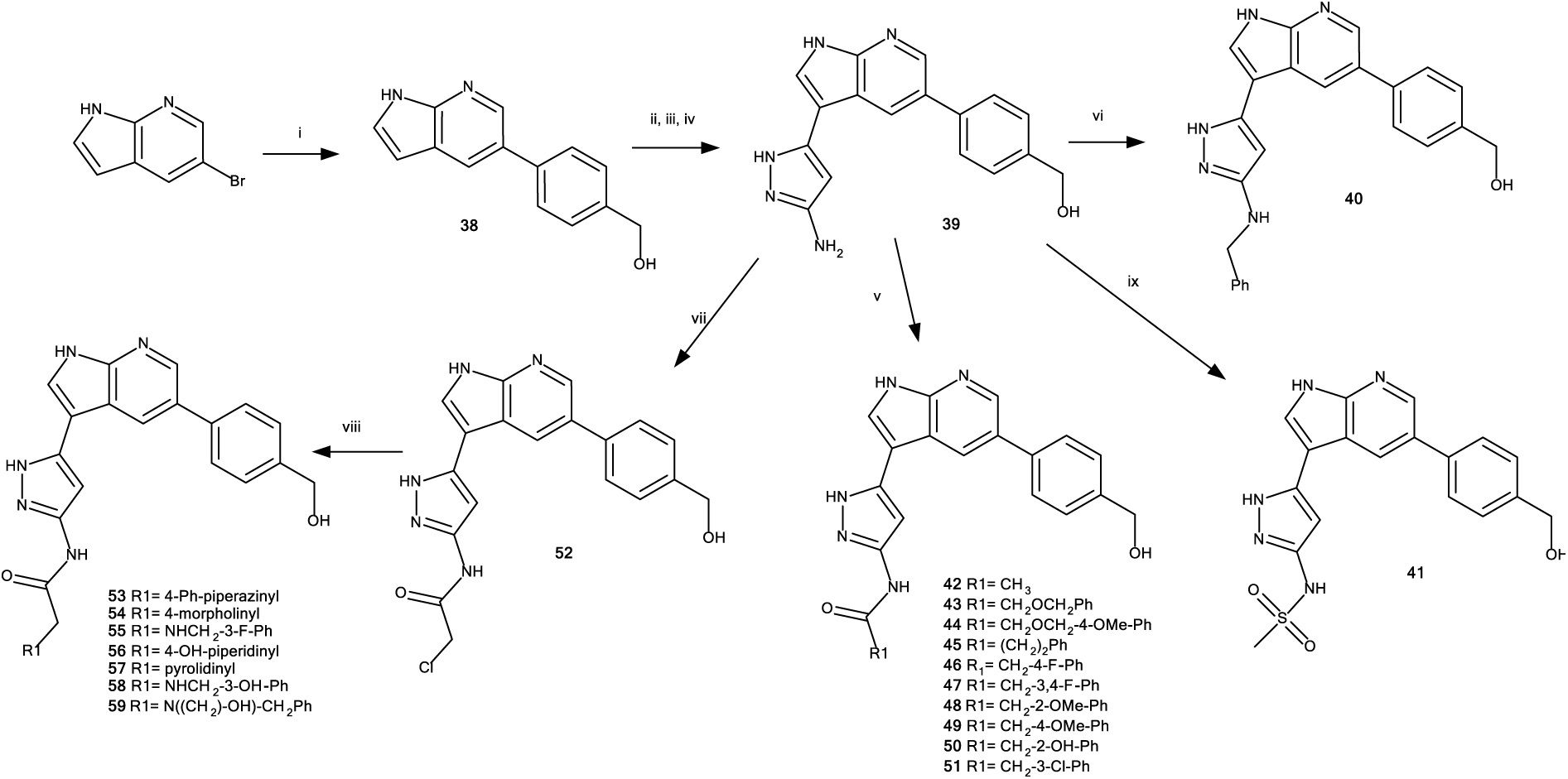

**Scheme 5. Synthesis of compounds 40-51 and 53-59**: ^a^Reagents and conditions: (i) 4-hydroxymethyl-phenylboronic acid, PdCl_2_(PPh_3_)_2_, Na_2_CO_3_ 2N, MeCN, 150°C, MW, 90 min; (ii) chloroacetyl chloride, AlCl_3_, DCM, 0°C to rt, 4 h; (iii) NaCN, DMF, 0°C, 1 h; (iv) hydrazine monohydrate, EtOH, 150°C, MW, 4 h; (v) acyl chloride, DIEA, DMF, rt, 1 h; (vi) benzaldehyde, NaBH_3_CN, MeOH, AcOH, rt, overnight; (vii) chloro-acetylchloride, DIEA, DMF, rt, 1h; (viii) amine, KI, MeCN, 100°C, MW, 15 min; (ix) MeSO_2_Cl, DIEA, THF, rt, 2h.

#### 2.3.2 Structure-activity relationship, biochemical, cellular evaluations and X-ray crystallography

In order to identify key structural features driving potency, all compounds’ analogues were tested for their inhibition of ERK2 and cell proliferation on A375 melanoma cancer cells (Table 2). The introduction of a hydroxymethyl group at the para position (compound **27**) resulted in a 7-fold increase in potency against ERK2 inhibition (IC50 = 593 nM). Based on this result, we decided to keep this group for the majority of the compounds in this second round of optimization and we introduce modification (amide or sulfonamide) on the pyrazole to interact with the catalytic lysine52 and hydrophobic moiety to create interaction with glycine-rich loop of ERK2 (Figure 4).

**Figure 4.**
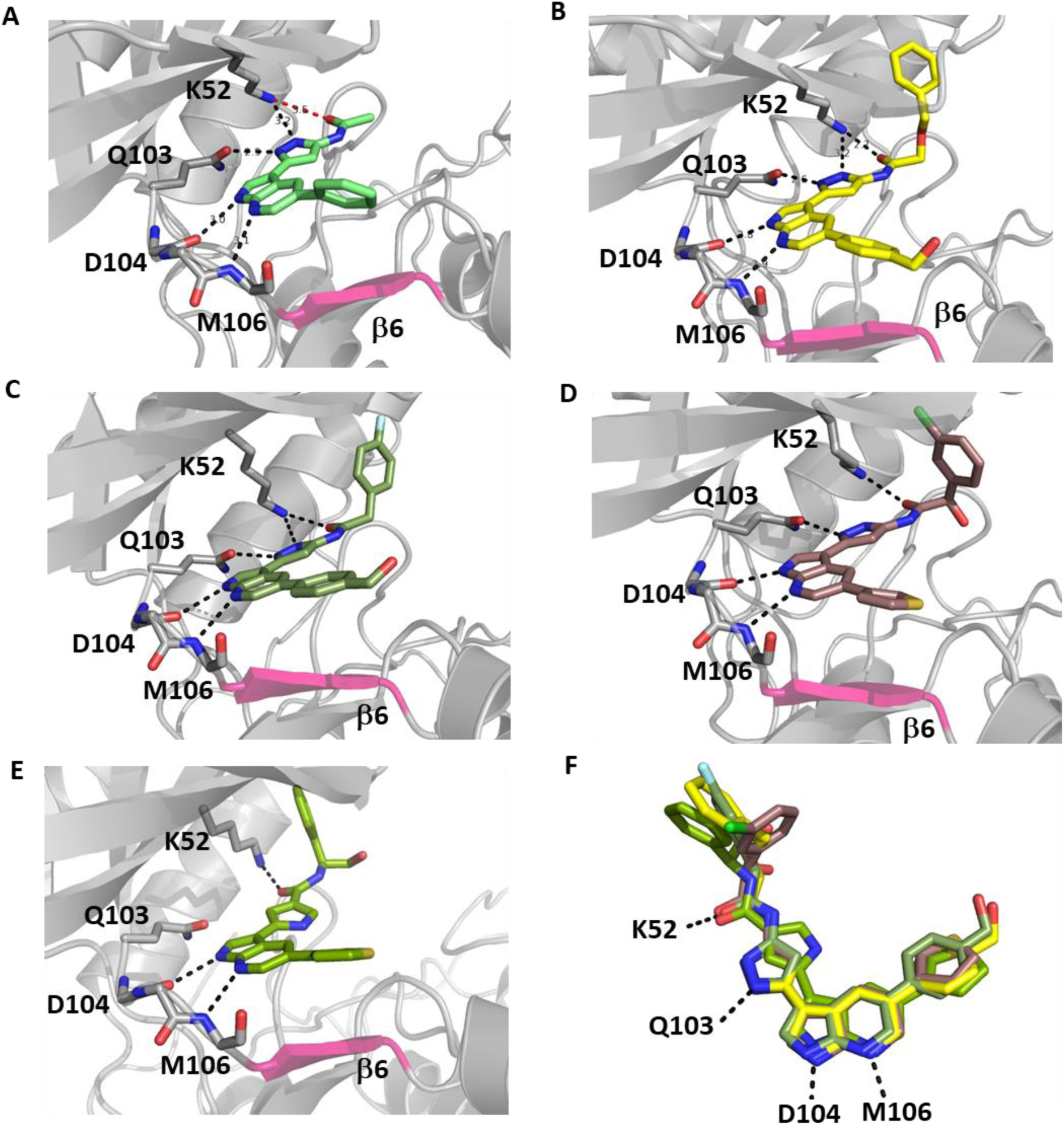
(a) Compound **31** within the ATP-binding site of ERK2 (b) Compound **43** within the ATP-binding site of ERK2 (c) Compound **46** within the ATP-binding site of ERK2 (d) Compound **88** within the ATP-binding site of ERK. (e) Compound **107** within the ATP-binding site of ERK. (f) superposition of compounds **31**, **43**, **46**, **88** and **107** showing the key hydrogen with the ATP-binding site of ERK2. In all panels, the hydrogen bonding is show in black dash with the residues of the hinge Asp104 and Met106, the gatekeeper Gln103 and the catalytic Lys52. Βeta sheet 6 is color in pink. Residues and compounds **31**, **43, 46, 88** and **107** are colored by element (C: light gray, light green, yellow, chartreuse, brown and limon respectively, O red, N, blue, F slight blue). ERK2 is shown in grey cartoon representation. Figure was rendered using PyMOL Molecular Graphics System.

Amide compound **31** demonstrated an improved inhibition of more than a factor 3 in inhibition (IC50 = 178 nM). The binding mode could be confirmed by X-ray crystallography (Figure 4A) and demonstrated that compound **31** kept the interaction of the parent compound **21** and allow another hydrogen bond with the catalytic lysine52. The analogue **42** of **31** carrying the hydromethyl modification allowed to get another 4-fold increase in ERK2 inhibition (IC50 = 42 nM). Replacement of the amide group by a sulfonamide group (**41**) led to a substantial loss of activity (IC50 = 73 nM). Based on these results, we decided to conserve the amide group and we explore the introduction of substituted aromatic and non-aromatic ring on this position (Compounds **43-51** and **53-59**). All these derivatives gave moderate or no significant improvement in the inhibition of ERK2 activity, except for **51** with a 3-chloro-phenyl group (IC50 = 6.9 nM) which could be attributed to the interaction of the choro substituent with the glycine-rich loop of ERK2 (Figure 4D). In term of cellular potency, all compounds showed a weak inhibition of cellular growth with EC50 in the micromolar range for the best compounds (as example **47** or **51**). This result is probably due to low cell penetration or to high efflux in A375 cells constituting a bias.

**Table 2.** ERK2 inhitory activities of 2^nd^ generation compounds.

| Compound | R<sub>1</sub> | R<sub>2</sub> | ERK2<br>IC<sub>50</sub><sup>a</sup> (nM) | A375<br>EC<sub>50</sub><sup>b</sup> (nM) | LE<sup>c</sup> | LLE<sup>c</sup> |
|---|---|---|---|---|---|---|
| **26** | 3-OH-Ph | H | 2390 | 5338 | 0.38 | 2.8 |
| **27** | 4-CH<sub>2</sub>OH-Ph | H | 593 | 4851 | 0.37 | 3.9 |
| **28** | 3-CH<sub>2</sub>OH-Ph | H | 1430 | 5391 | 0.37 | 3.5 |
| **36** | Ph | NHCH<sub>2</sub>-4-pyridinyl | 500 | nd | 0.32 | 2.7 |
| **37** | Ph | NH(CH<sub>2</sub>)<sub>2</sub>-Ph | 290 | nd | 0.32 | 0.7 |
| **40** | 4-CH<sub>2</sub>OH-Ph | NHCH<sub>2</sub>-Ph | 41 | 1304 | 0.34 | 3.3 |
| **31** | Ph | NHCOCH<sub>3</sub> | 178 | nd | 0.39 | 3.6 |
| **42** | 4-CH<sub>2</sub>OH-Ph | NHCOCH<sub>3</sub> | 42 | >10000 | 0.40 | 5.4 |
| **41** | 4-CH<sub>2</sub>OH-Ph | NHSO<sub>2</sub>CH<sub>3</sub> | 73 | >10000 | 0.37 | 5.5 |
| **32** | Ph | NHCOCH<sub>2</sub>OCH<sub>2</sub>Ph | 63 | nd | 0.32 | 2.6 |
| **43** | 4-CH<sub>2</sub>OH-Ph | NHCOCH<sub>2</sub>OCH<sub>2</sub>Ph | 29 | 1544 | 0.31 | 4.0 |
| **33** | Ph | NHCOCH<sub>2</sub>OCH<sub>2</sub>-4-OMe-Ph | 36 | nd | 0.35 | 2.9 |
| **44** | 4-CH<sub>2</sub>OH-Ph | NHCOCH<sub>2</sub>OCH<sub>2</sub>-4-OMe-Ph | 34 | 7439 | 0.31 | 4.0 |
| **45** | 4-CH<sub>2</sub>OH-Ph | NHCO(CH<sub>2</sub>)<sub>2</sub>Ph | 20 | 1195 | 0.33 | 3.6 |
| **46** | 4-CH<sub>2</sub>OH-Ph | NHCOCH<sub>2</sub>-4-F-Ph | 19 | 2032 | 0.32 | 4.0 |
| **47** | 4-CH<sub>2</sub>OH-Ph | NHCOCH<sub>2</sub>-3,4-diF-Ph | 55 | 1324 | 0.29 | 2.9 |
| **48** | 4-CH<sub>2</sub>OH-Ph | NHCOCH<sub>2</sub>-2-OMe-Ph | 30 | 2294 | 0.31 | 4.0 |
| **34** | Ph | NHCOCH<sub>2</sub>-3-I-Ph | 20 | 1733 | 0.35 | 2.0 |
| **51** | 4-CH<sub>2</sub>OH-Ph | NHCOCH<sub>2</sub>-3-Cl-Ph | 6.9 | 1237 | 0.35 | 3.9 |
| **49** | 4-CH<sub>2</sub>OH-Ph | NHCOCH<sub>2</sub>-4-OMe-Ph | 30 | >10000 | 0.30 | 3.4 |
| **50** | 4-CH<sub>2</sub>OH-Ph | NHCOCH<sub>2</sub>-2-OH-Ph | 39 | 1680 | 0.35 | 4.6 |
| **53** | 4-CH<sub>2</sub>OH-Ph | NHCOCH<sub>2</sub>-4-Ph-piperazinyl | 173 | 3574 | 0.25 | 2.7 |
| **54** | 4-CH<sub>2</sub>OH-Ph | NHCOCH<sub>2</sub>-4-morpholinyl | 17 | >10000 | 0.34 | 5.6 |
| **55** | 4-CH<sub>2</sub>OH-Ph | NHCOCH<sub>2</sub>NHCH<sub>2</sub>-3-F-Ph | 37 | >10000 | 0.30 | 5.2 |
| **56** | 4-CH<sub>2</sub>OH-Ph | NHCOCH<sub>2</sub>-4-OH-piperidinyl | 66 | >10000 | 0.30 | 5.9 |
| **57** | 4-CH<sub>2</sub>OH-Ph | NHCOCH<sub>2</sub>-pyrolidinyl | 59 | >10000 | 0.33 | 4.4 |
| **35** | Ph | NHCOCH<sub>2</sub>-3-OH-Ph | 34 | 6659 | 0.34 | 3.6 |
| **58** | Ph | NHCOCH<sub>2</sub>NHCH<sub>2</sub>-3-OH-Ph | 131 | 6028 | 0.29 | 3.2 |
| **59** | Ph | NHCOCH<sub>2</sub>N((CH<sub>2</sub>)<sub>2</sub>OH)-CH<sub>2</sub>Ph | 40 | 4058 | 0.30 | 3.0 |

<sup>a</sup> IC<sub>50</sub> value was calculated from dose-response inhibition curves and represent the mean value of two independent measurements (N=2).
<sup>b</sup> EC<sub>50</sub> value was calculated from dose-response inhibition curves and represent the mean value of two independent measurements (N=2). nd=not determine.
<sup>C</sup> LE and LLE for analogues are presented.

### 2.4 Last round of compound optimization

#### 2.4.1 Design and synthesis of analogues based on compound **51**

Firstly, we decided to keep the 3-chloro-phenyl group of compound **51** to explore the chemical space around the 4-hydroxymethyl-phenyl group of compound **51** with the introduction of different substituents in ortho, meta or para position of the phenyl ring, a modification of the aromatic ring (thiophene) or replacement of the aromatic ring by a morpholine moiety (compounds **62-72** and **74-77**). Compounds **62-72** (Scheme 6) were prepared by an adaptation of the protocol illustrated in scheme 5. In these conditions, we decided to inverse the Suzuki reaction and the formation of the pyrazole ring steps, allowing a faster synthesis of a diverse set of analogues. Introduction of amide, sulfonamide, urea, thiourea for compounds **74-77** was obtained by the introduction of Boc-protected amine **73**, follow by a trivial Boc-deprotection under acidic condition (TFA/DCM). Finally, amine could react with acyl chloride, sulfonyl chloride, isocyanate or thioisocyanate to give the corresponding final compounds **74** to **77**.

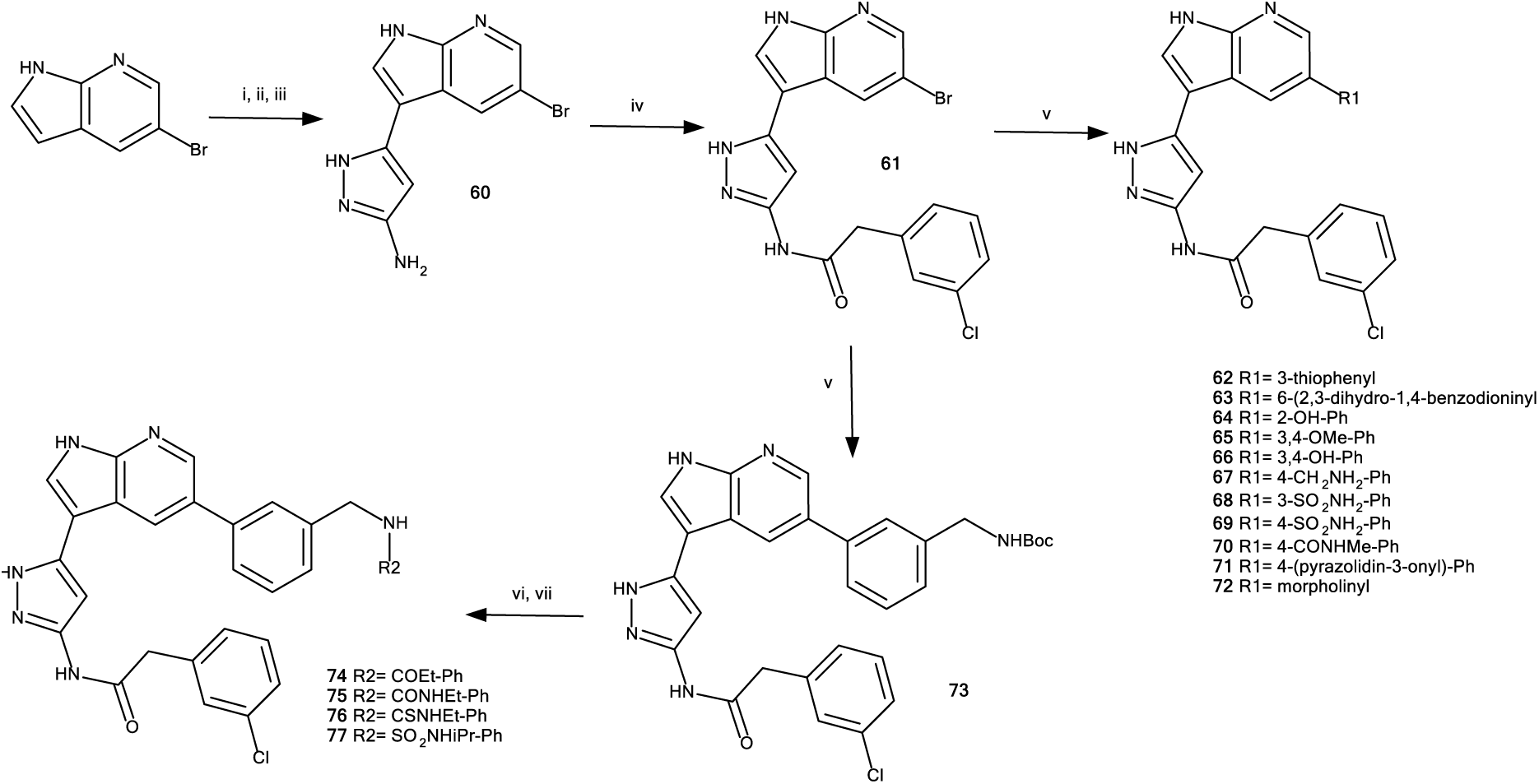

**Scheme 6. Synthesis of compounds 62-72 and 74-77**: ^a^Reagents and conditions: (i) chloroacetyl chloride, AlCl_3_, DCM, 0°C to rt, 4 h; (ii) NaCN, DMF, 0°C, 1 h; (iii) hydrazine monohydrate, EtOH, 150°C, MW, 4 h; (v) 3-chloro-phenylacetyl chloride, DIEA, DMF, rt, 1 h; (v) aryl boronic acid, PdCl_2_(PPh_3_)_2_, Na_2_CO_3_ 2N, MeCN, 150°C, MW, 90 min or morpholine, RuPhos, RuPhosPdG2, LiHMDS, THF, 65°C, 4h; (vi) TFA, DCM, rt, 1h; (vii) reactant, DIEA, DMF, rt, 2h or overnight.

**Table 3.** ERK2 inhitory activities of compounds 62-72 and 74-77.

| Compound | R<sub>1</sub> | ERK2<br>IC<sub>50</sub><sup>a</sup> (nM) | A375<br>EC<sub>50</sub><sup>b</sup> (nM) | LE<sup>c</sup> | LLE<sup>c</sup> |
|---|---|---|---|---|---|
| **62** | 3-thiophenyl | 20 | 1368 | 0.36 | 2.7 |
| **63** | 6-(2,3-dihydro-1,4-benzodioxinyl) | 593 | 1492 | 0.37 | 2.1 |
| **64** | 2-OH-Ph | 52 | 2777 | 0.32 | 2.8 |
| **65** | 3,4-diOMe-Ph | 55 | 1310 | 0.29 | 2.3 |
| **66** | 3,4-diOH-Ph | 37 | 1192 | 0.31 | 2.7 |
| **67** | 4-CH<sub>2</sub>NH<sub>2</sub>-Ph | 31 | 3331 | 0.32 | 3.2 |
| **74** | 3-CH<sub>2</sub>NHCOEt-Ph | 24 | 2222 | 0.29 | 2.9 |
| **75** | 3-CH<sub>2</sub>NHCONHEt-Ph | 33 | 5327 | 0.28 | 2.6 |
| **76** | 3-CH<sub>2</sub>NHCSNHEt-Ph | 31 | 5327 | 0.28 | 2.5 |
| **77** | 3-CH<sub>2</sub>NHSO<sub>2</sub>NHiPr-Ph | 37 | 3475 | 0.27 | 2.6 |
| **68** | 3-SO<sub>2</sub>NH<sub>2</sub>-Ph | 9 | >10000 | 0.33 | 4.4 |
| **69** | 4-SO<sub>2</sub>NHMe-Ph | 13 | 5591 | 0.32 | 3.6 |
| **70** | 4-CONHMe-Ph | 14 | 5760 | 0.33 | 3.7 |
| **71** | 4-(5-pyrazolidin-3-onyl)-Ph | 3 | 4660 | 0.33 | 5.8 |
| **72** | morpholinyl | 3.5 | 3052 | 0.39 | 5.0 |

<sup>a</sup> IC<sub>50</sub> value was calculated from dose-response inhibition curves and represent the mean value of two independent measurements (N=2).
<sup>b</sup> EC<sub>50</sub> value was calculated from dose-response inhibition curves and represent the mean value of two independent measurements (N=2). nd=not determined.
<sup>C</sup> LE and LLE for analogues are presented.

Secondly, we combined the modifications at these two positions (compound **85-97**, Table 4) and finally replaced the pyrazole by a pyrole to more particularly study the influence of this ring (compound X-Y, Table 4). Compounds **85-97** were obtained by a 5-steps synthesis (Scheme 7) with the same synthetic pathway describe for Scheme 6.

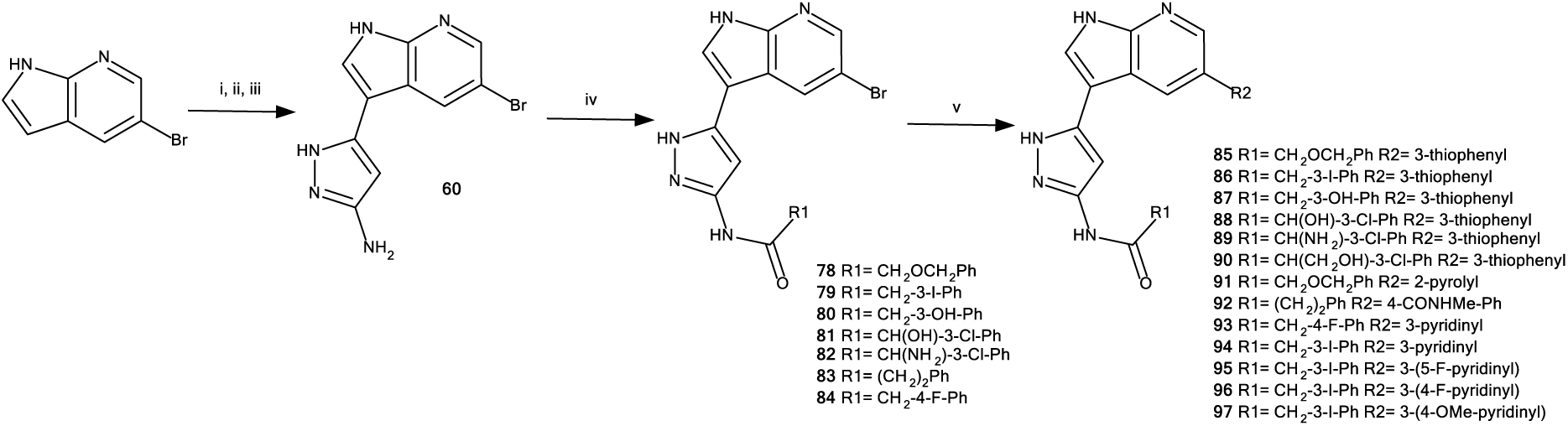

**Scheme 7. Synthesis of compounds 85-97**: ^a^Reagents and conditions: (i) chloroacetyl chloride, AlCl_3_, DCM, 0°C to rt, 4 h; (ii) NaCN, DMF, 0°C, 1 h; (iii) hydrazine monohydrate, EtOH, 150°C, MW, 4 h; (v) acyl chloride, DIEA, DMF, rt, 1 h; (v) aryl boronic acid, PdCl_2_(PPh_3_)_2_, Na_2_CO_3_ 2N, MeCN, 150°C, MW, 90 min.

Pyrrole analogues **105-107** were obtained by 6-steps synthesis (Scheme 8). We started from commercial 5-bromo-7-azaindole and performed a protection using mesyl chloride under strong basic conditions to deprotonated the azaindole. Bromo derivative **98** was condensed with morpholine under Buchwald-Hartig conditions to obtain compound **99**. Iodation of the position 3 of the 7-azaindole under radical reaction using iodo-N-succinimide, followed by a Suzuki reaction allowed to obtain compound **101**. Ester could then be saponified and the corresponding acid was engaged in a classical amide coupling using HATU to afford the different amide **102-104**. Finally, MES deprotection occured using TBAF to give the final products **105-107**.

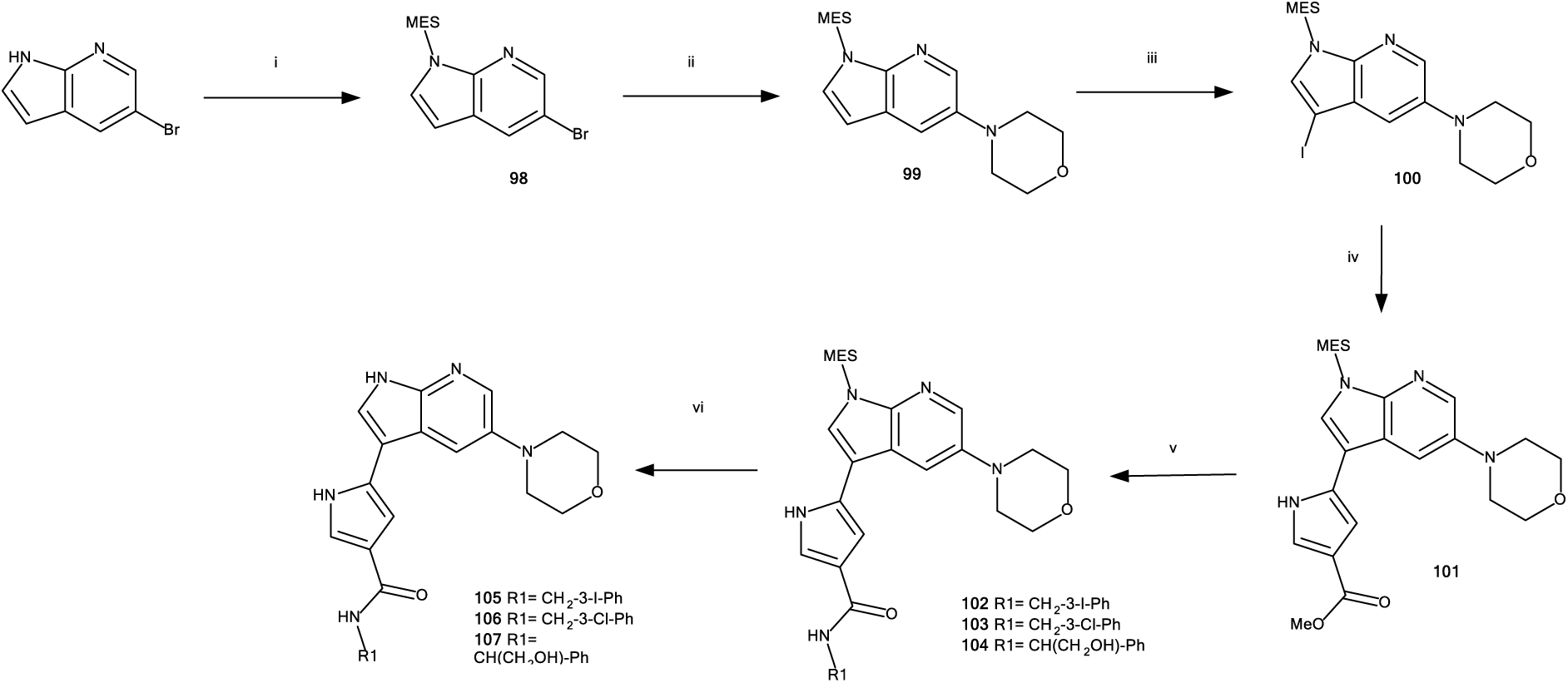

**Scheme 8. Synthesis of compounds 105-107:** Reagents and conditions: (i) SEMCl, NaH, DMF, 0°C to rt, overnight; (ii) morpholine, Pd_2_db_3_, tBuONa, xantphos, toluene, 110°C, 2 h; (iii) NIS, acetone, rt, 1 h; (iv) arylboronate, PdCl_2_(PPh_3_)_2,_ Na_2_CO_3_ 2N, MeCN, 70°C, 1 h; (v) KOH, MeOH, H_2_O, 80°C, 1 h then amine, HATU, DIEA, DMF, rt, overnight; (vi) ethylenediamine, TBAF, THF, 66°C, overnight.

Pyrrole analogue **111** was obtained by 4-steps synthesis (Scheme 9). We started from commercial 3-iodo-5-bromo-7-azaindole and performed a protection using tosyl chloride under strong basic conditions to deprotonate the azaindole. Position 3 of the 7-azaindole with an iodo substituent could selectively react with arylboronate derivative under mild Suzuki reaction at 70 °C. Then, position 5 with a bromo substituent react under Suzuki reaction at 150°C using microwave with the concomitant tosyl deprotection of the 7-azaindole. Ester **110** could be saponified and the corresponding acid is engaged in a classical amide coupling using HATU to afford compound **111**.

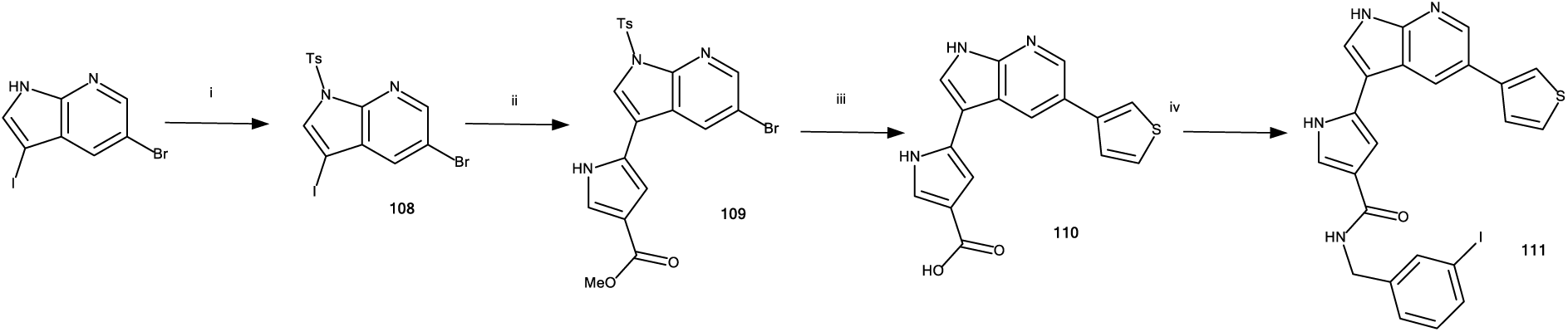

**Scheme 9. Synthesis of compound 111**: Reagents and conditions: (i) TsCl, NaH, THF, 0°C to rt, overnight; (ii) arylboronate, PdCl_2_(PPh_3_)_2,_ Na_2_CO_3_ 2N, MeCN, 70°C, 1 h; (iii) arylboronic acid, Na_2_CO_3_ 2N, MeCN, 150°C, MW, 20 min then NaOH, MeOH, H2O, 80°C, 1 h; (iv) amine, HATU, DIEA, DMF, rt, overnight.

#### 2.4.2 Structure-activity relations, biochemical, cellular evaluations and x-ray crystallography

In order to identify key structural features driving potency, all compounds’ analogues were tested for their inhibition of ERK2 and cell proliferation on A375 melanoma cancer cells. (Table 3) It appeared that the modification of the para-hydroxymethylphenyl tolerates a large variety of substituents since this position is solvent exposed. The IC_50_ of this series of compounds were between 3 to 60 nM except for compound **63**. The different modification in the ortho, meta and para position of the aromatic ring or changing the aromatic ring (thiophene, **62**) did not allow to increase the potency, except for **71** (IC_50_= 3 nM). None of these modification permit to increase the cell potency which behave in the micromolar range. As a result, the replacement of the aromatic ring by a non-aromatic ring (morpholine) gave an increase on potency (**72**, IC_50_ = 3.5 nM). This group had been introduced to obtain a compound with a non-flap shape to try to improve cell penetration but cell potency was not better.

**Table 4.**
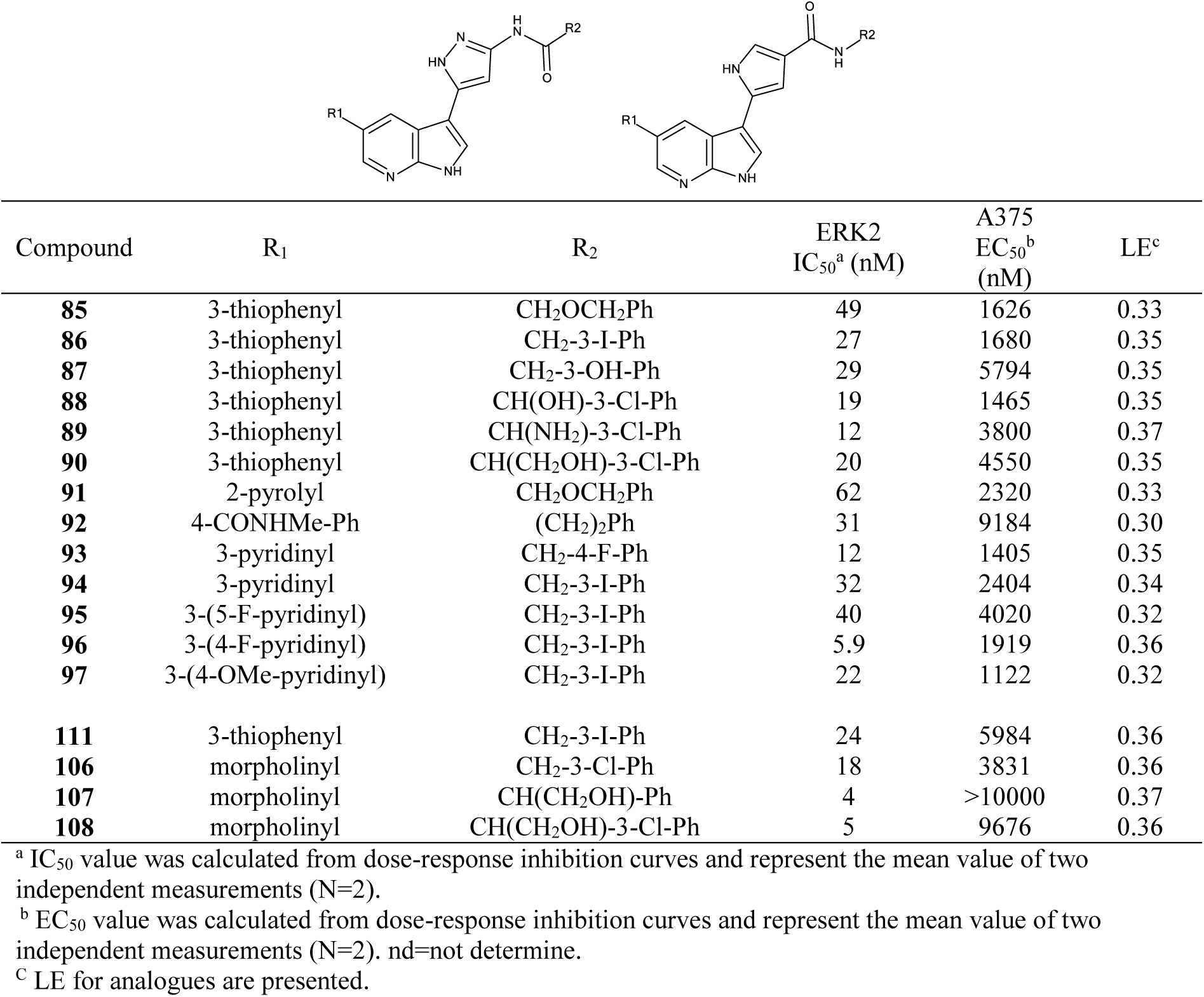
ERK2 inhitory activities of compounds X.

| Compound | R<sub>1</sub> | R<sub>2</sub> | ERK2 IC<sub>50</sub><sup>a</sup> (nM) | A375 EC<sub>50</sub><sup>b</sup> (nM) | LE<sup>c</sup> |
|---|---|---|---|---|---|
| **85** | 3-thiophenyl | CH<sub>2</sub>OCH<sub>2</sub>Ph | 49 | 1626 | 0.33 |
| **86** | 3-thiophenyl | CH<sub>2</sub>-3-I-Ph | 27 | 1680 | 0.35 |
| **87** | 3-thiophenyl | CH<sub>2</sub>-3-OH-Ph | 29 | 5794 | 0.35 |
| **88** | 3-thiophenyl | CH(OH)-3-Cl-Ph | 19 | 1465 | 0.35 |
| **89** | 3-thiophenyl | CH(NH<sub>2</sub>)-3-Cl-Ph | 12 | 3800 | 0.37 |
| **90** | 3-thiophenyl | CH(CH<sub>2</sub>OH)-3-Cl-Ph | 20 | 4550 | 0.35 |
| **91** | 2-pyrolyl | CH<sub>2</sub>OCH<sub>2</sub>Ph | 62 | 2320 | 0.33 |
| **92** | 4-CONHMe-Ph | (CH<sub>2</sub>)<sub>2</sub>Ph | 31 | 9184 | 0.30 |
| **93** | 3-pyridinyl | CH<sub>2</sub>-4-F-Ph | 12 | 1405 | 0.35 |
| **94** | 3-pyridinyl | CH<sub>2</sub>-3-I-Ph | 32 | 2404 | 0.34 |
| **95** | 3-(5-F-pyridinyl) | CH<sub>2</sub>-3-I-Ph | 40 | 4020 | 0.32 |
| **96** | 3-(4-F-pyridinyl) | CH<sub>2</sub>-3-I-Ph | 5.9 | 1919 | 0.36 |
| **97** | 3-(4-OMe-pyridinyl) | CH<sub>2</sub>-3-I-Ph | 22 | 1122 | 0.32 |
| **111** | 3-thiophenyl | CH<sub>2</sub>-3-I-Ph | 24 | 5984 | 0.36 |
| **106** | morpholinyl | CH<sub>2</sub>-3-Cl-Ph | 18 | 3831 | 0.36 |
| **107** | morpholinyl | CH(CH<sub>2</sub>OH)-Ph | 4 | >10000 | 0.37 |
| **108** | morpholinyl | CH(CH<sub>2</sub>OH)-3-Cl-Ph | 5 | 9676 | 0.36 |

<sup>a</sup> IC<sub>50</sub> value was calculated from dose-response inhibition curves and represent the mean value of two independent measurements (N=2).
<sup>b</sup> EC<sub>50</sub> value was calculated from dose-response inhibition curves and represent the mean value of two independent measurements (N=2). nd=not determine.
<sup>C</sup> LE for analogues are presented.

## Conclusion

In this study, we successfully demonstrated the potential of a fragment-based drug discovery (FBDD) approach combined with X-ray crystallography for the identification and optimization of novel ERK2 inhibitors. Starting from a library of 167 fragments, we identified 14 hits, including the original 7-azaindole scaffold, which provided a promising starting point for further chemical optimization.

Through successive rounds of structure-guided design and synthesis, we established important structure–activity relationships and identified key chemical features responsible for improving ERK2 inhibition. In particular, the introduction of a pyrazole moiety, the optimization of the phenyl substituent and the addition of appropriate amide-containing groups resulted in a significant increase in potency. Several optimized compounds displayed strong biochemical activity, reaching nanomolar IC₅₀ values, with the most potent derivatives exhibiting IC₅₀ values in the low nanomolar range.

Despite this promising enzymatic activity, the cellular antiproliferative effects remained relatively moderate, suggesting that further optimization is required to improve cellular potency, potentially through enhanced cell permeability and reduced efflux.

Overall, this work highlights the value of combining X-ray crystallographic screening, structure-based drug design and medicinal chemistry to develop new ERK2 inhibitor chemotypes. The identified compounds provide valuable starting points for further optimization and offer new opportunities for the development of potent ERK2 inhibitors. Future investigations will focus on improving their cellular activity and evaluating their potential as therapeutic candidates for cancers driven by aberrant MAPK/ERK signaling.

## 3. Experimental section

### 3.1 ERK2 expression, purification and crystallization

The overproduction and purification of rat Erk2 protein were performed using standard protocols as described previously (le Maire et al., 2011^xv^). Erk2 crystals were grown using the sitting-drop vapour diffusion method at 18°C. Drops were formed by mixing 1 µl protein solution with an equal volume of mother liquor consisting of 100 mM MES pH 6.5, 200 mM ammonium sulfate, 20 mM β-mercaptoethanol, 26%(w/v) PEG MME 2000 and were equilibrated over 0.5 ml of the same solution. Crystals formed in about 3–6 days. The crystallization procedure was optimized by the seeding method using the Seed Bead protocol (Hampton Research) as described previously (Gelin et al. 2015^xvi^). A stock solution for seeding was prepared from one crystal vortexed in a microcentrifuge tube with 500 ml reservoir solution. Serial dilutions were prepared and the optimal dilution was determined by trial assays.

### 3.2 Structure determination of ligand-ERK2

For fragment and compound soaking, 0.1 M DMSO stock solutions were made. 0.2 μl DMSO fragment or compound stock solution was added to the growing drop for 2h to 6 h before flash freezing and data collection. Crystals were cryoprotected by eliminating the excess of the mother liquor onto the loop. X-ray diffraction data were collected at the European Synchrotron Radiation Facility in Grenoble, France, on beamlines BM30, ID14-1, ID14-2, ID14-3, ID14-4 and ID29. Data were integrated and processed using XDS. The crystals belong to the space group P2_1_ (*a*=49Å, *b*=71 Å and *c*=61 Å; α=90° β=109° and γ=90°) with one monomer in the asymmetric unit. The structures were solved by molecular replacement using PDB entry 5UMO as the search model. Bound ligands were manually identified and fitted into *F*_o_*– F*_c_ electron density using Coot. The structures were refined by rounds of rebuilding in Coot and refinement using Phenix. Data collection and refinement statistics for crystal structures are presented in Supplementary Tables 1 to 8.

### 3.3 Enzymatic inhibition of human ERK2

To assess compounds capacity to inhibit ERK2 enzymatic activity, Z’-Lyte biochemical assay from Life technologies was used according to manufacturer’s instructions. Briefly, black 384-well plates containing 100 nl of 100X compound solution in 100% DMSO, 2.4 µl kinase buffer, 5 µl 2X MAPK1 (ERK2) mixture and 2.5 µl 4X ATP solution were used. Plates were shaken for 30 seconds and incubated for 60 minutes at room temperature. Then, 5 µl of a 1:1024 dilution of Development Reagent A was added. Plates were shaken for 30 seconds and incubated for 60 minutes at room temperature. A plate reader was used to read fluorescence. In this assay, ERK2 enzyme was used at a concentration of 0.4 µg/ml (5.74 nM) at ATP Km (100 µM). Kinase buffer consisted of 50 mM HEPES pH 7.5, 0.01% BRIJ-35, 10 mM MgCl2, 1 mM EGTA. Compounds IC_50_ were determined with a 3-fold serial dilution (10 point titrations in duplicate).

### 3.4 Cell line proliferation assay

A cell line assay was used to determine compounds capacity to inhibit cell proliferation. A375 cells (malignant melanoma) were grown to near 80% confluence and seeded at 4000 cells per 100 µl per well in DMEM with 10% FBS in 96-well flat bottom plates. Cells were incubated for 24 hours at 37°C under 5% CO_2_. 100 µl compound solutions were added to cells and incubated for 72 hours at 37°C. Total volume of media was 200 µl per well. Compounds were screened in 0.15% DMSO (final) using 6 point titrations in duplicate. Negative control wells consisted of vehicle only (0.15% DMSO in 10% FBS DMEM). After 72 hours of compound treatment, SDS 1% (final) was added to positive control wells for 15 minutes at 37°C. Then, medium was discarded and replaced by 100 µl per well of a MTT solution (3-[4.5-dimethylthiazol-2-yl]-2.5-diphenyltetrazolium bromide) (Sigma, Cat#M5655) at 0.5 mg/ml in 10% FBS DMEM. Cells were incubated for 4 hours at 37°C. MTT reaction was stopped and homogenized by the addition of 100 µl per well of SDS 10% 0.01M HCl. After 2 hours at 37°C, absorbance was measured at 570 nm in a Bio-Tek plate reader (PowerWave HT). Percent of proliferation inhibition was calculated using negative controls (0.15% DMSO) as 0% growth inhibition and positive controls (1% SDS) as 100% growth inhibition. IC_50_ values (concentration inducing a half-maximal growth inhibition) were determined by non-linear regression analysis of the inhibition curve generated by mean replicate values (using a sigmoid dose-response with variable Hill Slope and constraining the top to a constant value of 100 and the bottom to a value between 0 and 50). Analysis was performed using GraphPad Prism software.

## Supporting information

supplementary experimental

## References

i Samatar AA, Poulikakos PI. Targeting RAS-ERK signalling in cancer: promises and challenges. Nat Rev Drug Discov. 2014 Dec;13(12):928–42. doi: 10.1038/nrd4281.

ii Caunt, C. J.; Sale, M. J.; Smith, P. D.; Cook, S. J. MEK1 and MEK2 Inhibitors and Cancer Therapy: the Long and Winding Road. Nat. Rev. Cancer 2015, 15 (10), 577−592.

iii Corcoran, R. B.; Settleman, J.; Engelman, J. A. Potential Therapeutic Strategies to Overcome Acquired Resistance to BRAF or MEK Inhibitors in BRAF Mutant Cancers. Oncotarget 2011, 2 (4), 336−346.

iv Little, A. S.; Smith, P. D.; Cook, S. J. Mechanisms of Acquired Resistance to ERK1/2 Pathway Inhibitors. Oncogene 2013, 32, 1207.

v Ryan, M. B.; Der, C. J.; Wang-Gillam, A.; Cox, A. D. Targeting ras-mutant cancers: Is erk the key? Trends Cancer 2015, 1, 183−198.

vi Robert, C.; Grob, J. J.; Stroyakovskiy, D.; Karaszewska, B.; Hauschild, A.; Levchenko, E.; Chiarion Sileni, V.; Schachter, J.; Garbe, C.; Bondarenko, I.; Gogas, H.; Mandalá, M.; Haanen, J. B. A. G.; Lebbé, C.; Mackiewicz, A.; Rutkowski, P.; Nathan, P. D.; Ribas, A.; Davies, M. A.; Flaherty, K. T.; Burgess, P.; Tan, M.; Gasal, E.; Voi, M.; Schadendorf, D.; Long, G. V. Five-year outcomes with dabrafenib plus trametinib in metastatic melanoma. N. Engl. J. Med. 2019, 381, 626−636.

vii Caunt, C. J.; Sale, M. J.; Smith, P. D.; Cook, S. J. Mek1 and mek2 inhibitors and cancer therapy: The long and winding road. Nat. Rev. Cancer 2015, 15, 577.

viii Kidger, A. M.; Sipthorp, J.; Cook, S. J. Erk1/2 inhibitors: New weapons to inhibit the ras-regulated raf-mek1/2-erk1/2 pathway. Pharmacol. Ther. 2018, 187, 45−60.

ix Ryan J. Sullivan, Jeffrey R. Infante, Filip Janku, Deborah Jean Lee Wong, Jeffrey A. Sosman, Vicki Keedy, Manish R. Patel, Geoffrey I. Shapiro, James W. Mier, Anthony W. Tolcher, Andrea Wang-Gillam, Mario Sznol, Keith Flaherty, Elizabeth Buchbinder, Richard D. Carvajal, Anna M. Varghese, Mario E. Lacouture, Antoni Ribas, Sapna P. Patel, Gary A. DeCrescenzo, Caroline M. Emery, Anna L. Groover, Saurabh Saha, Mary Varterasian, Dean J. Welsch, David M. Hyman, Bob T. Li; First-in-Class ERK1/2 Inhibitor Ulixertinib (BVD-523) in Patients with MAPK Mutant Advanced Solid Tumors: Results of a Phase I Dose-Escalation and Expansion Study. Cancer Discov 1 February 2018; 8 (2): 184–195. 10.1158/2159-8290.CD-17-1119

x Blake JF, Burkard M, Chan J, Chen H, Chou KJ, Diaz D, Dudley DA, Gaudino JJ, Gould SE, Grina J, Hunsaker T, Liu L, Martinson M, Moreno D, Mueller L, Orr C, Pacheco P, Qin A, Rasor K, Ren L, Robarge K, Shahidi-Latham S, Stults J, Sullivan F, Wang W, Yin J, Zhou A, Belvin M, Merchant M, Moffat J, Schwarz JB. Discovery of (S)-1-(1-(4-Chloro-3-fluorophenyl)-2-hydroxyethyl)-4-(2-((1-methyl-1H-pyrazol-5-yl)amino)pyrimidin-4-yl)pyridin-2(1H)-one (GDC-0994), an Extracellular Signal-Regulated Kinase 1/2 (ERK1/2) Inhibitor in Early Clinical Development. J Med Chem. 2016 Jun 23;59(12):5650–60. doi: 10.1021/acs.jmedchem.6b00389.

xi Heightman TD, Berdini V, Bevan L, Buck IM, Carr MG, Courtin A, Coyle JE, Day JEH, East C, Fazal L, Griffiths-Jones CM, Howard S, Kucia-Tran J, Martins V, Muench S, Munck JM, Norton D, O’Reilly M, Palmer N, Pathuri P, Peakman TM, Reader M, Rees DC, Rich SJ, Shah A, Wallis NG, Walton H, Wilsher NE, Woolford AJ, Cooke M, Cousin D, Onions S, Shannon J, Watts J, Murray CW. Discovery of ASTX029, A Clinical Candidate Which Modulates the Phosphorylation and Catalytic Activity of ERK1/2. J Med Chem. 2021 Aug 26;64(16):12286–12303. doi: 10.1021/acs.jmedchem.1c00905.

xii Boga SB, Deng Y, Zhu L, Nan Y, Cooper AB, Shipps GW Jr, Doll R, Shih NY, Zhu H, Sun R, Wang T, Paliwal S, Tsui HC, Gao X, Yao X, Desai J, Wang J, Alhassan AB, Kelly J, Patel M, Muppalla K, Gudipati S, Zhang LK, Buevich A, Hesk D, Carr D, Dayananth P, Black S, Mei H, Cox K, Sherborne B, Hruza AW, Xiao L, Jin W, Long B, Liu G, Taylor SA, Kirschmeier P, Windsor WT, Bishop R, Samatar AA. MK-8353: Discovery of an Orally Bioavailable Dual Mechanism ERK Inhibitor for Oncology. ACS Med Chem Lett. 2018 Jun 14;9(7):761–767. doi: 10.1021/acsmedchemlett.8b00220.

xiii Gelin M, Delfosse V, Allemand F, Hoh F, Sallaz-Damaz Y, Pirocchi M, Bourguet W, Ferrer JL, Labesse G, Guichou JF. Combining ‘dry’ co-crystallization and in situ diffraction to facilitate ligand screening by X-ray crystallography. Acta Crystallogr D Biol Crystallogr. 2015 Aug;71(Pt 8):1777–87. doi: 10.1107/S1399004715010342.

xiv Bollag G, Hirth P, Tsai J, Zhang J, Ibrahim PN, Cho H, Spevak W, Zhang C, Zhang Y, Habets G, Burton EA, Wong B, Tsang G, West BL, Powell B, Shellooe R, Marimuthu A, Nguyen H, Zhang KY, Artis DR, Schlessinger J, Su F, Higgins B, Iyer R, D’Andrea K, Koehler A, Stumm M, Lin PS, Lee RJ, Grippo J, Puzanov I, Kim KB, Ribas A, McArthur GA, Sosman JA, Chapman PB, Flaherty KT, Xu X, Nathanson KL, Nolop K. Clinical efficacy of a RAF inhibitor needs broad target blockade in BRAF-mutant melanoma. Nature. 2010 Sep 30;467(7315):596–9. doi: 10.1038/nature09454.

xv le Maire A, Gelin M, Pochet S, Hoh F, Pirocchi M, Guichou JF, Ferrer JL, Labesse G. In-plate protein crystallization, in situ ligand soaking and X-ray diffraction. Acta Crystallogr D Biol Crystallogr. 2011 Sep;67(Pt 9):747–55. doi: 10.1107/S0907444911023249.

xvi Gelin M, Delfosse V, Allemand F, Hoh F, Sallaz-Damaz Y, Pirocchi M, Bourguet W, Ferrer JL, Labesse G, Guichou JF. Combining ‘dry’ co-crystallization and in situ diffraction to facilitate ligand screening by X-ray crystallography. Acta Crystallogr D Biol Crystallogr. 2015 Aug;71(Pt 8):1777–87. doi: 10.1107/S1399004715010342.

