## supplementary experimental for "Fragment-based design and synthesis guided by X-ray screening to identify new lead chemotypes inhibiting ERK2 protein kinase"

### 4. Experimental section

#### *4.1. Chemistry*

All reactions were carried out under an inert atmosphere (argon) unless otherwise stated. The temperatures were reported in degrees Celsius ($^\circ$C); all operations were carried out at room or ambient temperature, that is, at a temperature in the range of 18–25 $^\circ$C. All solvents and reagents were purchased from commercial sources and were used without further purification except otherwise stated. Reactions were monitored by thin layer chromatography (TLC) and LC-MS. The products were purified by silica gel or reverse-phase silica gel column chromatography. $^1$H NMR spectra were obtained by a Bruker NT-D (1H, 400 MHz) with $CDCl_3$ or DMSO-d6 as the solvents and TMS as the internal standard. The purity of all title compounds was confirmed by monitoring at 254 nm to be >95 % by HPLC.

##### *4.1.1. 1-(5-Bromo-1H-pyrrolo[2,3-b]pyridin-3-yl)ethan-1-one (**1**)*

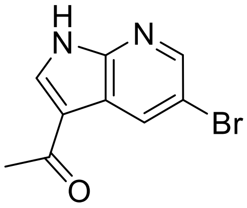


To a solution of 5-bromo-1*H*-pyrrolo[2,3-*b*]pyridine (1.00 g, 5.08 mmol) in dry DCM (50 mL) was added $AlCl_3$ (3.4 g, 25.56 mmol) at 0 $^\circ$C under argon. The mixture was allowed to reach RT in 10 min and the solution was stirred for 1 h at RT. Then acetyl chloride (1.8 mL, 25.22 mmol) was slowly added under argon and the mixture was stirred at RT overnight. MeOH was slowly added until the solution becomes clear and the solution was concentrated under reduced pressure. The reaction mixture was then poured into water (30 mL) and EtOAc (100 mL), decanted and the organic layer was washed with water (2 x 30 mL). The organic layer was dried over $Na_2SO_4$, filtrated and evaporated under reduced pressure to afford 1-(5-bromo-1*H*-pyrrolo[2,3-*b*]pyridin-3-yl)ethan-1-one (1.04 g, 4.35 mmol, 86 % yield) as a yellow solid. $^1$H NMR (400 MHz, CDCl3) δ 7.98 (d, J = 3.6 Hz, 1H), 7.90 (s, 1H), 7.77 (d, J = 8.4 Hz, 2H), 7.29 (d, J = 8.4 Hz, 2H), 6.69 (d, J = 3.6 Hz, 1H), 3.89 (s, 3H), 2.41 (s, 3H). m/z (ES+), [M+H]+ = 382.9.

##### *4.1.2. 1-(5-Bromo-1-tosyl-1H-pyrrolo[2,3-b]pyridin-3-yl)ethan-1-one (**2**)*

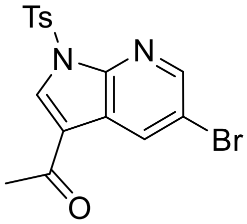


To a solution of 1-(5-bromo-1*H*-pyrrolo[2,3-*b*]pyridin-3-yl)ethan-1-one (compound **1**, 1.04 g, 4.35 mmol) in dry DMF (50 mL) was slowly added NaH (210 mg, 5.22 mmol, 60% purity) at 0 $^\circ$C under argon. The mixture was stirred at 0°C for 15 min then tosyl chloride (1.00 g, 5.22 mmol) diluted in dry DMF (5 mL) was added under argon at 0°C. The mixture was allowed to reach RT overnight. The reaction mixture was diluted with AcOEt (200 mL), washed with water (3 x 50 mL), dried over $Na_2SO_4$, filtrated and evaporated under reduced pressure. The crude product was finally triturated with 20 mL of a mixture of AcOEt/Hexanes (1/9), filtrated and dried under vacuum to afford 1-(5-bromo-1-tosyl-1*H*-pyrrolo[2,3-*b*]pyridin-3-yl)ethan-1-one (1.38 g, 3.51 mmol, 81 % yield) as a yellow solid. $^1H$ NMR (400 MHz, CDCl3) δ 7.98 (d, J = 3.6 Hz, 1H), 7.90 (s, 1H), 7.77 (d, J = 8.4 Hz, 2H), 7.29 (d, J = 8.4 Hz, 2H), 6.69 (d, J = 3.6 Hz, 1H), 3.89 (s, 3H), 2.41 (s, 3H). m/z (ES+), [M+H]+ = 382.9.

##### *4.1.3. (E)-1-(5-Bromo-1-tosyl-1H-pyrrolo[2,3-b]pyridin-3-yl)-3-(dimethylamino)prop-2-en-1-one (**3**)*

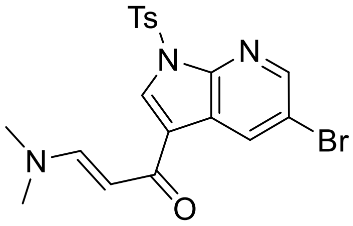


1-(5-Bromo-1-tosyl-1*H*-pyrrolo[2,3-*b*]pyridin-3-yl)ethan-1-one (compound **2**, 1.38 g, 3.51 mmol) was dissolved in DMF DMA (5 mL) and the solution was heated at 100°C for 22h under argon. The reaction mixture was then diluted with AcOEt (200 mL), washed with water (3 x 50 mL), dried over $Na_2SO_4$, filtrated and evaporated under reduced pressure. The crude product was triturated with 20 mL of a mixture of AcOEt/Hexanes (2/8), filtrated and dried under vacuum to afford (*E*)-1-(5-bromo-1-tosyl-1*H*-pyrrolo[2,3-*b*]pyridin-3-yl)-3-(dimethylamino)prop-2-en-1-one (1.12 g, 2.50 mmol, 71 % yield) as a yellow solid. $^1H$ NMR (400 MHz, CDCl3) δ 7.98 (d, J = 3.6 Hz, 1H), 7.90 (s, 1H), 7.77 (d, J = 8.4 Hz, 2H), 7.29 (d, J = 8.4 Hz, 2H), 6.69 (d, J = 3.6 Hz, 1H), 3.89 (s, 3H), 2.41 (s, 3H). m/z (ES+), [M+H]+ = 382.9.

##### *4.1.4. 5-Bromo-3-(1H-pyrazol-5-yl)-1-tosyl-1H-pyrrolo[2,3-b]pyridine (**4**)*

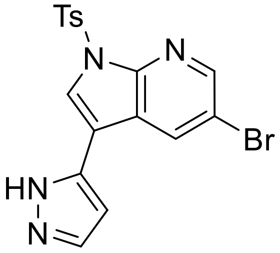


A solution of (*E*)-1-(5-bromo-1-tosyl-1*H*-pyrrolo[2,3-*b*]pyridin-3-yl)-3-(dimethylamino)prop-2-en-1-one (compound **3**, 1.12 g, 2.50 mmol) and hydrazine monohydrate (0.15 mL, 3.00 mmol) in EtOH 96% (20 mL) was heated under microwaves at 150°C for 1 h. The reaction mixture was then concentrated under reduced pressure, diluted with AcOEt (200 mL), washed with water (3 x 50 mL), dried over $Na_2SO_4$, filtrated and evaporated under reduced pressure. The crude product was finally triturated with 20 mL of a mixture of AcOEt/Hexanes (2/8), filtrated and dried under vacuum to afford 5-bromo-3-(1*H*-pyrazol-5-yl)-1-tosyl-1*H*-pyrrolo[2,3-*b*]pyridine (0.79 g, 1.89 mmol, 76 % yield) as a yellow solid. $^1H$ NMR (400 MHz, CDCl3) δ 7.98 (d, J = 3.6 Hz, 1H), 7.90 (s, 1H), 7.77 (d, J = 8.4 Hz,

2H), 7.29 (d, J = 8.4 Hz, 2H), 6.69 (d, J = 3.6 Hz, 1H), 3.89 (s, 3H), 2.41 (s, 3H). m/z (ES+), [M+H]+ = 382.9.

##### *4.1.5. 5-Phenyl-3-(1H-pyrazol-5-yl)-1H-pyrrolo[2,3-b]pyridine (**5**)*

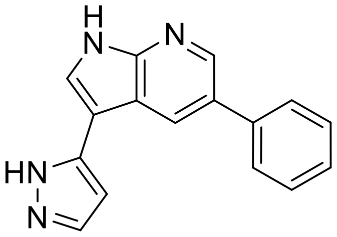


5-Bromo-3-(1*H*-pyrazol-5-yl)-1-tosyl-1*H*-pyrrolo[2,3-*b*]pyridine (compound **4**, 100 mg, 0.24 mmol), phenylboronic acid (32 mg, 0.26 mmol), MeCN (3 mL) and aqueous solution of $Na_2CO_3$ 2N (2 mL) were added in a 10 mL microwave reactor. Argon was bubbled through the mixture for 10 min and $PdCl_2(PPh_3)_2$ (17 mg, 24.3 µmol) was then added under argon. The mixture was heated under microwaves at 150°C for 20 min. The reaction solution was poured into water (100 mL) and extracted with AcOEt (3 x 30 mL). Combined organic layers were dried over $Na_2SO_4$, filtrated and evaporated under reduced pressure. The crude product was finally purified by column chromatography (RP C18, water/MeCN gradient) to afford 5-phenyl-3-(1*H*-pyrazol-5-yl)-1*H*-pyrrolo[2,3-*b*]pyridine (18 mg, 69.2 µmol, 29 % yield) as a white solid. $^1H$ NMR (400 MHz, CDCl3) δ 7.98 (d, J = 3.6 Hz, 1H), 7.90 (s, 1H), 7.77 (d, J = 8.4 Hz, 2H), 7.29 (d, J = 8.4 Hz, 2H), 6.69 (d, J = 3.6 Hz, 1H), 3.89 (s, 3H), 2.41 (s, 3H). m/z (ES+), [M+H]+ = 382.9.

##### *4.1.6. 3-(3-(1H-Pyrazol-5-yl)-1H-pyrrolo[2,3-b]pyridin-5-yl)phenol (**6**)*

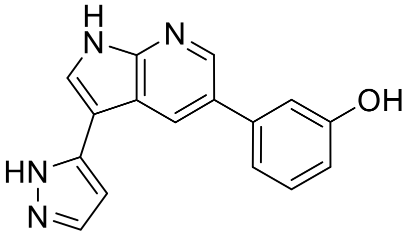


Compound **6** was obtained by the procedure described previously for compound **5**, starting from (3-hydroxyphenyl)boronic acid (40 mg, 0.26 mmol) instead of phenylboronic acid. The crude product was purified by column chromatography ($SiO_2$, AcOEt/Hexanes gradient) to afford 3-(3-(1*H*-pyrazol-5-yl)-1*H*-pyrrolo[2,3-*b*]pyridin-5-yl)phenol (18 mg, 65.2 µmol, 27 % yield) as a yellow solid. $^1H$ NMR (400 MHz, CDCl3) δ 7.98 (d, J = 3.6 Hz, 1H), 7.90 (s, 1H), 7.77 (d, J = 8.4 Hz, 2H), 7.29 (d, J = 8.4 Hz, 2H), 6.69 (d, J = 3.6 Hz, 1H), 3.89 (s, 3H), 2.41 (s, 3H). m/z (ES+), [M+H]+ = 382.9.

##### *4.1.7. (4-(3-(1H-Pyrazol-5-yl)-1H-pyrrolo[2,3-b]pyridin-5-yl)phenyl)methanol (**7**)*

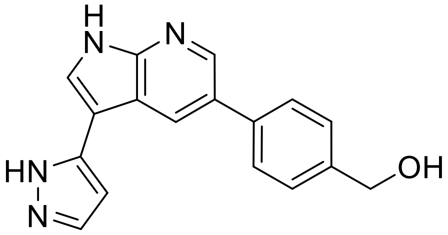



Compound **7** was obtained by the procedure described previously for compound **5**, starting from (4-(hydroxymethyl)phenyl)boronic acid (44 mg, 0.26 mmol) instead of phenylboronic acid. The crude product was purified by column chromatography ($SiO_2$, AcOEt/MeOH gradient) to afford (4-(3-(1*H*-pyrazol-5-yl)-1*H*-pyrrolo[2,3-*b*]pyridin-5-yl)phenyl)methanol (20 mg, 69.0 µmol, 28 % yield) as a white solid. $^1H$ NMR (400 MHz, CDCl3) δ 7.98 (d, J = 3.6 Hz, 1H), 7.90 (s, 1H), 7.77 (d, J = 8.4 Hz, 2H), 7.29 (d, J = 8.4 Hz, 2H), 6.69 (d, J = 3.6 Hz, 1H), 3.89 (s, 3H), 2.41 (s, 3H). m/z (ES+), [M+H]+ = 382.9.

##### *4.1.8. (3-(3-(1H-Pyrazol-5-yl)-1H-pyrrolo[2,3-b]pyridin-5-yl)phenyl)methanol (**8**)*

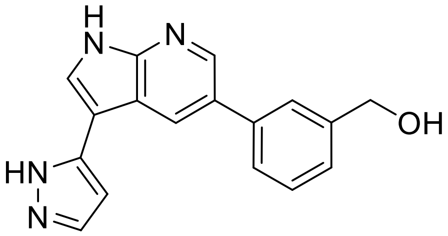



Compound **8** was obtained by the procedure described previously for compound **5**, starting from (3-(hydroxymethyl)phenyl)boronic acid (40 mg, 0.26 mmol) instead of phenylboronic acid. The crude product was purified by column chromatography ($SiO_2$, AcOEt/MeOH gradient) to afford (3-(3-(1*H*-pyrazol-5-yl)-1*H*-pyrrolo[2,3-*b*]pyridin-5-yl)phenyl)methanol (44 mg, 151.7 µmol, 63 % yield) as a white solid. $^1H$ NMR (400 MHz, CDCl3) δ 7.98 (d, J = 3.6 Hz, 1H), 7.90 (s, 1H), 7.77 (d, J = 8.4 Hz, 2H), 7.29 (d, J = 8.4 Hz, 2H), 6.69 (d, J = 3.6 Hz, 1H), 3.89 (s, 3H), 2.41 (s, 3H). m/z (ES+), [M+H]+ = 382.9.

##### *4.1.9. 5-Bromo-1-tosyl-1H-pyrrolo[2,3-b]pyridine (**9**)*

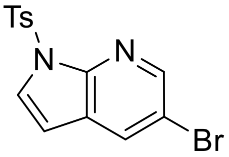



To a solution of 5-bromo-1*H*-pyrrolo[2,3-*b*]pyridine (5.00 g, 25.38 mmol) in dry DMF (20 mL) was slowly added NaH (1.22 g, 30.46 mmol, 60% purity) at 0 ◦C under argon. The mixture was stirred at 0°C for 15 min then tosyl chloride (5.80 g, 30.46 mmol) diluted in dry DMF (10 mL) was added at 0°C under argon. The mixture was allowed to reach RT overnight and diluted with AcOEt (150 mL), washed with water (3 x 50 mL), dried over $Na_2SO_4$, filtrated and evaporated under reduced pressure. The crude product was finally triturated with 50 mL of a mixture of AcOEt/Hexanes (1/9), filtrated and dried under vacuum to afford 5-bromo-1-tosyl-1*H*-pyrrolo[2,3-*b*]pyridine (8.11 g, 23.11 mmol, 91 % yield) as an off-white solid. $^1H$ NMR (400 MHz, CDCl3) δ 7.98 (d, J = 3.6 Hz, 1H), 7.90 (s, 1H), 7.77

(d, J = 8.4 Hz, 2H), 7.29 (d, J = 8.4 Hz, 2H), 6.69 (d, J = 3.6 Hz, 1H), 3.89 (s, 3H), 2.41 (s, 3H). m/z (ES+), [M+H]+ = 382.9.

##### *4.1.10. 5-Phenyl-1H-pyrrolo[2,3-b]pyridine (**10**)*

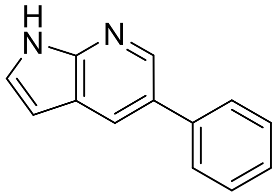



5-Bromo-1-tosyl-1*H*-pyrrolo[2,3-*b*]pyridine (compound **9**, 2 g, 5.70 mmol), phenylboronic acid (834 mg, 6.84 mmol), MeCN (10 mL) and aqueous solution of $Na_2CO_3$ 2N (5 mL) were added in a 35 mL microwave reactor. Argon was bubbled through the mixture for 10 min and $PdCl_2(PPh_3)_2$ (200 mg, 285 µmol) was then added under argon. The mixture was heated under microwaves at 150°C for 90 min, then poured into water (100 mL) and extracted with AcOEt (3 x 30 mL). Combined organic layers were dried over $Na_2SO_4$, filtrated and evaporated under reduced pressure. The solid was dissolved in a mixture of THF (14 mL) and MeOH (7 mL), cooled at 0°C and $Cs_2CO_3$ (3.71 g, 11.40 mmol) was added. The reaction mixture was stirred at RT for 3 h. Then water (200 mL) was added and the aqueous layer was extracted with AcOEt (3 x 50 mL). Combined organic layers were dried over $Na_2SO_4$, filtrated and evaporated under reduced pressure. The crude compound was purified by column chromatography ($SiO_2$, AcOEt/Hexanes gradient) to afford 5-phenyl-1*H*-pyrrolo[2,3-*b*]pyridine (570 mg, 2.94 mmol, 52 % yield) as a yellow solid. $^1H$ NMR (400 MHz, CDCl3) δ 7.98 (d, J = 3.6 Hz, 1H), 7.90 (s, 1H), 7.77 (d, J = 8.4 Hz, 2H), 7.29 (d, J = 8.4 Hz, 2H), 6.69 (d, J = 3.6 Hz, 1H), 3.89 (s, 3H), 2.41 (s, 3H). m/z (ES+), [M+H]+ = 382.9.

##### *4.1.11. 2-Chloro-1-(5-phenyl-1H-pyrrolo[2,3-b]pyridin-3-yl)ethan-1-one (**11**)*

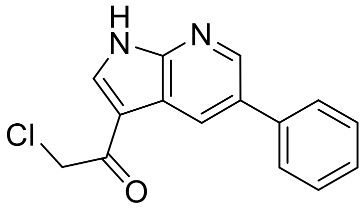



To a solution of 5-phenyl-1*H*-pyrrolo[2,3-*b*]pyridine (compound **10**, 600 mg, 3.09 mmol) in dry DCM (10 mL) was slowly added $AlCl_3$ (2.06 g, 13.5 mmol) at 0 ◦C under argon. The mixture was allowed to reach RT in 1h then chloroacetyl chloride (1.20 mL, 15.5 mmol) was slowly added at 0°C under argon. The mixture was stirred at 0°C for 10 min and allowed to reach RT in 4 h. MeOH was slowly added at 0°C until the solution becomes clear and the solution was concentrated under reduced pressure. The reaction mixture was then poured into water (30 mL) and EtOAc (100 mL), decanted and the organic layer was washed with water (2 x 30 mL). The organic layer was dried over $Na_2SO_4$, filtrated and evaporated under reduced pressure. The crude compound was finally triturated with MeOH (20 mL), filtrated and dried under vacuum to afford 2-chloro-1-(5-phenyl-1*H*-pyrrolo[2,3-*b*]pyridin-3-yl)ethan-1-one (830 mg, 3.07 mmol, 99 % yield) as a yellow solid. $^1H$ NMR (400 MHz,

CDCl3) δ 7.98 (d, J = 3.6 Hz, 1H), 7.90 (s, 1H), 7.77 (d, J = 8.4 Hz, 2H), 7.29 (d, J = 8.4 Hz, 2H), 6.69 (d, J = 3.6 Hz, 1H), 3.89 (s, 3H), 2.41 (s, 3H). m/z (ES+), [M+H]+ = 382.9.

##### *4.1.12. 3-Oxo-3-(5-phenyl-1H-pyrrolo[2,3-b]pyridin-3-yl)propanenitrile (**12**)*

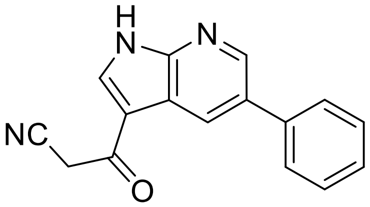


To a solution of 2-chloro-1-(5-phenyl-1*H*-pyrrolo[2,3-*b*]pyridin-3-yl)ethan-1-one (compound **11**, 725 mg, 2.68 mmol) in dry DMF (2 mL) was added NaCN (263 mg, 5.36 mmol) at 0 ◦C under argon. The mixture was stirred at 0°C for 1h then a saturated $NaHCO_3$ solution (50 mL) was added. The mixture was extracted with AcOEt (3 x 20 mL). Combined organic layers were washed with water (3 x 20 mL), dried over $Na_2SO_4$, filtrated and evaporated under reduced pressure to afford 3-oxo-3-(5-phenyl-1*H*-pyrrolo[2,3-*b*]pyridin-3-yl)propanenitrile (596 mg, 2.28 mmol, 85 % yield) as a yellow solid. $^1H$ NMR (400 MHz, CDCl3) δ 7.98 (d, J = 3.6 Hz, 1H), 7.90 (s, 1H), 7.77 (d, J = 8.4 Hz, 2H), 7.29 (d, J = 8.4 Hz, 2H), 6.69 (d, J = 3.6 Hz, 1H), 3.89 (s, 3H), 2.41 (s, 3H). m/z (ES+), [M+H]+ = 382.9.

##### *4.1.13. 5-(5-Phenyl-1H-pyrrolo[2,3-b]pyridin-3-yl)-1H-pyrazol-3-amine (**13**)*

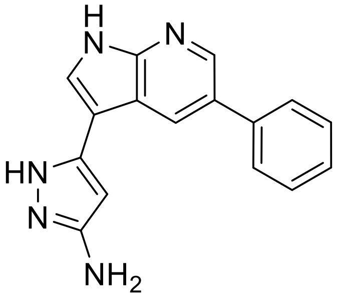


A solution of 3-oxo-3-(5-phenyl-1*H*-pyrrolo[2,3-*b*]pyridin-3-yl)propanenitrile (compound **12**, 596 g, 2.28 mmol) and hydrazine monohydrate (0.56 mL, 11.40 mmol) in EtOH 96% (15 mL) was heated under microwaves at 150°C for 4 h. The reaction mixture was concentrated under reduced pressure, poured into AcOEt (100 mL), washed with water (3 x 30 mL), dried over $Na_2SO_4$, filtrated and evaporated under reduced pressure. The crude product was triturated with 10 mL of a mixture of AcOEt/Hexanes (1/9), filtrated and dried under vacuum. The crude compound was finally purified by column chromatography ($SiO_2$, AcOEt/MeOH gradient) to afford 5-(5-phenyl-1*H*-pyrrolo[2,3-*b*]pyridin-3-yl)-1*H*-pyrazol-3-amine (218 mg, 0.79 mmol, 35 % yield) as a slightly green solid. $^1H$ NMR (400 MHz, CDCl3) δ 7.98 (d, J = 3.6 Hz, 1H), 7.90 (s, 1H), 7.77 (d, J = 8.4 Hz, 2H), 7.29 (d, J = 8.4 Hz, 2H), 6.69 (d, J = 3.6 Hz, 1H), 3.89 (s, 3H), 2.41 (s, 3H). m/z (ES+), [M+H]+ = 382.9.

##### *4.1.14. 5-(5-Phenyl-1H-pyrrolo[2,3-b]pyridin-3-yl)-N-(pyridin-4-ylmethyl)-1H-pyrazol-3-amine (**14**)*

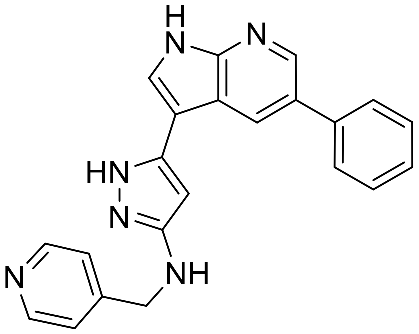



To a solution of 5-(5-phenyl-1*H*-pyrrolo[2,3-*b*]pyridin-3-yl)-1*H*-pyrazol-3-amine (compound **13**, 19 mg, 69.1 µmol), isonicotinaldehyde (6.5 µL, 69.1 µmol) in a mixture of MeOH (0.9 mL) and AcOH (0.1 mL) was added $NaBH_3CN$ (6.5 mg, 103.2 µmol) at 0°C under argon. The reaction solution was stirred at RT overnight, then poured into a saturated $NaHCO_3$ solution (60 mL), extracted with AcOEt (3 x 20 mL), dried over $Na_2SO_4$, filtrated and evaporated under reduced pressure. The crude product was finally purified by column chromatography ($SiO_2$, AcOEt/MeOH gradient) to afford 5-(5-phenyl-1*H*-pyrrolo[2,3-*b*]pyridin-3-yl)-*N*-(pyridin-4-ylmethyl)-1*H*-pyrazol-3-amine (11 mg, 30.1 µmol, 44 % yield) as a yellow solid. $^1H$ NMR (400 MHz, CDCl3) δ 7.98 (d, J = 3.6 Hz, 1H), 7.90 (s, 1H), 7.77 (d, J = 8.4 Hz, 2H), 7.29 (d, J = 8.4 Hz, 2H), 6.69 (d, J = 3.6 Hz, 1H), 3.89 (s, 3H), 2.41 (s, 3H). m/z (ES+), [M+H]+ = 382.9.

##### *4.1.15. N-Phenethyl-5-(5-phenyl-1H-pyrrolo[2,3-b]pyridin-3-yl)-1H-pyrazol-3-amine (**15**)*

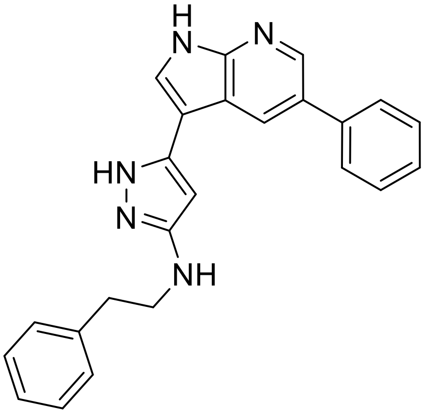



Compound **15** was obtained by the procedure described previously for compound **14**, starting from 2-phenylacetaldehyde (7.7 µL, 69.1 µmol) instead of isonicotinaldehyde. The crude product was purified by column chromatography ($SiO_2$, AcOEt/MeOH gradient) to afford *N*-phenethyl-5-(5-phenyl-1*H*-pyrrolo[2,3-*b*]pyridin-3-yl)-1*H*-pyrazol-3-amine (2 mg, 5.3 µmol, 8 % yield) as a white solid. $^1H$ NMR (400 MHz, CDCl3) δ 7.98 (d, J = 3.6 Hz, 1H), 7.90 (s, 1H), 7.77 (d, J = 8.4 Hz, 2H), 7.29 (d, J = 8.4 Hz, 2H), 6.69 (d, J = 3.6 Hz, 1H), 3.89 (s, 3H), 2.41 (s, 3H). m/z (ES+), [M+H]+ = 382.9.

##### *4.1.16. N-(5-(5-Phenyl-1H-pyrrolo[2,3-b]pyridin-3-yl)-1H-pyrazol-3-yl)acetamide (**16**)*

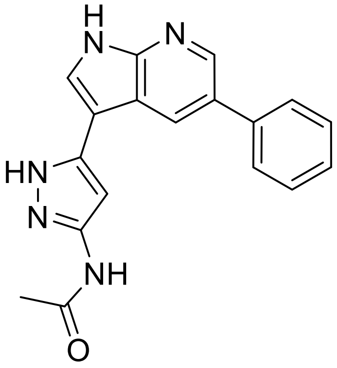



To a solution of 5-(5-phenyl-1*H*-pyrrolo[2,3-*b*]pyridin-3-yl)-1*H*-pyrazol-3-amine (compound **13**, 20 mg, 72.7 µmol) in dry DMF (1 mL) was added at 0°C under argon, acetyl chloride (5.2 µL, 72.7 µmol) and DIEA (16.3 µL, 94.5 µmol). The reaction solution was stirred at RT for 1 h, then poured into AcOEt (60 mL), washed with water (3 x 20 mL), dried over $Na_2SO_4$, filtrated and evaporated under reduced pressure. The crude product was finally purified by column chromatography ($SiO_2$, AcOEt/MeOH gradient) to afford *N*-(5-(5-phenyl-1*H*-pyrrolo[2,3-*b*]pyridin-3-yl)-1*H*-pyrazol-3-yl)acetamide (3 mg, 9.5 µmol, 13 % yield) as a white solid. $^1H$ NMR (400 MHz, CDCl3) δ 7.98 (d, J = 3.6 Hz, 1H), 7.90 (s, 1H), 7.77 (d, J = 8.4 Hz, 2H), 7.29 (d, J = 8.4 Hz, 2H), 6.69 (d, J = 3.6 Hz, 1H), 3.89 (s, 3H), 2.41 (s, 3H). m/z (ES+), [M+H]+ = 382.9.

##### *4.1.17. 2-(Benzyloxy)-N-(5-(5-phenyl-1H-pyrrolo[2,3-b]pyridin-3-yl)-1H-pyrazol-3-yl)acetamide (**17**)*

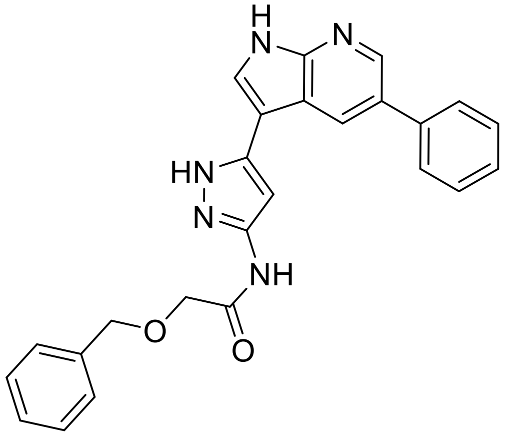



Compound **17** was obtained by the procedure described previously for compound **16**, starting from 2-(benzyloxy)acetyl chloride (12.4 µL, 80.0 µmol) instead of acetyl chloride. The crude product was purified by column chromatography (RP C18, wer/MeCN gradient) to afford 2-(benzyloxy)-*N*-(5-(5-phenyl-1*H*-pyrrolo[2,3-*b*]pyridin-3-yl)-1*H*-pyrazol-3-yl)acetamide (5 mg, 10.1 µmol, 16 % yield) as a white solid. $^1H$ NMR (400 MHz, CDCl3) δ 7.98 (d, J = 3.6 Hz, 1H), 7.90 (s, 1H), 7.77 (d, J = 8.4 Hz, 2H), 7.29 (d, J = 8.4 Hz, 2H), 6.69 (d, J = 3.6 Hz, 1H), 3.89 (s, 3H), 2.41 (s, 3H). m/z (ES+), [M+H]+ = 382.9.

##### *4.1.18. 2-(4-Methoxyphenyl)-N-(5-(5-phenyl-1H-pyrrolo[2,3-b]pyridin-3-yl)-1H-pyrazol-3-yl)acetamide (**18**)*

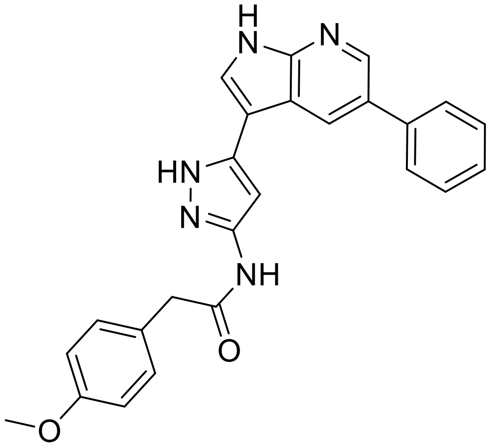



Compound **17** was obtained by the procedure described previously for compound **16**, starting from 2-(4-methoxyphenyl)acetyl chloride (12.2 µL, 80.0 µmol) instead of acetyl chloride. The crude product was purified by column chromatography (RP C18, wer/MeCN gradient) to afford 2-(4-methoxyphenyl)-*N*-(5-(5-phenyl-1*H*-pyrrolo[2,3-*b*]pyridin-3-yl)-1*H*-pyrazol-3-yl)acetamide (6 mg, 14.2 µmol, 19 % yield) as a white solid. $^1H$ NMR (400 MHz, CDCl3) δ 7.98 (d, J = 3.6 Hz, 1H), 7.90 (s, 1H), 7.77 (d, J = 8.4 Hz, 2H), 7.29 (d, J = 8.4 Hz, 2H), 6.69 (d, J = 3.6 Hz, 1H), 3.89 (s, 3H), 2.41 (s, 3H). m/z (ES+), [M+H]+ = 382.9.

##### *4.1.19. 1-(5-Bromo-1H-pyrrolo[2,3-b]pyridin-3-yl)-2-chloroethan-1-one (**19**)*

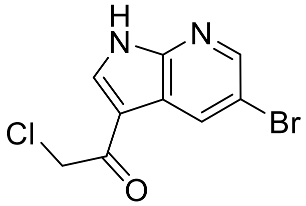



Compound **19** was obtained by the procedure described previously for compound **11**, starting from 5-bromo-1*H*-pyrrolo[2,3-*b*]pyridine (1 g, 5.08 mmol) instead of 5-phenyl-1*H*-pyrrolo[2,3-*b*]pyridine. 1-(5-Bromo-1*H*-pyrrolo[2,3-*b*]pyridin-3-yl)-2-chloroethan-1-one (1.28 g, 4.67 mmol, 92 % yield) was obtained as a yellow solid. $^1H$ NMR (400 MHz, CDCl3) δ 7.98 (d, J = 3.6 Hz, 1H), 7.90 (s, 1H), 7.77 (d, J = 8.4 Hz, 2H), 7.29 (d, J = 8.4 Hz, 2H), 6.69 (d, J = 3.6 Hz, 1H), 3.89 (s, 3H), 2.41 (s, 3H). m/z (ES+), [M+H]+ = 382.9.

##### *4.1.20. 3-(5-Bromo-1H-pyrrolo[2,3-b]pyridin-3-yl)-3-oxopropanenitrile (**20**)*

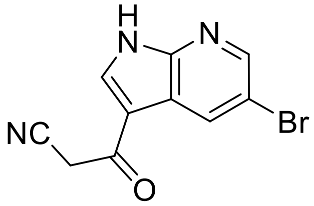

Compound **20** was obtained by the procedure described previously for compound **12**, starting from 1-(5-bromo-1*H*-pyrrolo[2,3-*b*]pyridin-3-yl)-2-chloroethan-1-one (compound **19**, 909 mg, 3.30 mmol) instead of 2-chloro-1-(5-phenyl-1*H*-pyrrolo[2,3-*b*]pyridin-3-yl)ethan-1-one, dry DMF (10 mL) and NaCN (326 mg, 6.65 mmol). The crude product was finally triturated with 30 mL of a mixture of AcOEt/Hexanes (1/9), filtrated and dried under vacuum to afford 3-(5-bromo-1*H*-pyrrolo[2,3-*b*]pyridin-3-yl)-3-oxopropanenitrile (750 mg, 2.83 mmol, 86 % yield) as a yellow solid. $^1H$ NMR (400 MHz, CDCl3) δ 7.98 (d, J = 3.6 Hz, 1H), 7.90 (s, 1H), 7.77 (d, J = 8.4 Hz, 2H), 7.29 (d, J = 8.4 Hz, 2H), 6.69 (d, J = 3.6 Hz, 1H), 3.89 (s, 3H), 2.41 (s, 3H). m/z (ES+), [M+H]+ = 382.9.

##### *4.1.21. 5-(5-Bromo-1H-pyrrolo[2,3-b]pyridin-3-yl)-1H-pyrazol-3-amine (**21**)*

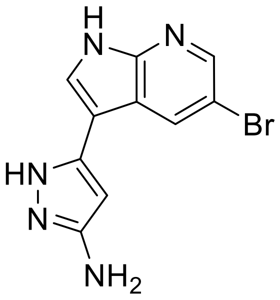


Compound **21** was obtained by the procedure described previously for compound **13**, starting from 3-(5-bromo-1*H*-pyrrolo[2,3-*b*]pyridin-3-yl)-3-oxopropanenitrile (compound **20**, 750 mg, 2.83 mmol) instead of 3-oxo-3-(5-phenyl-1*H*-pyrrolo[2,3-*b*]pyridin-3-yl)propanenitrile, absolute EtOH (10 mL) instead of EtOH 96% and hydrazine monohydrate (691 µL, 14.2 mmol). The crude compound was finally purified by column chromatography (RP C18, water/MeCN gradient) to afford 5-(5-bromo-1*H*-pyrrolo[2,3-*b*]pyridin-3-yl)-1*H*-pyrazol-3-amine (226 mg, 0.81 mmol, 29 % yield) as a yellow solid. $^1H$ NMR (400 MHz, CDCl3) δ 7.98 (d, J = 3.6 Hz, 1H), 7.90 (s, 1H), 7.77 (d, J = 8.4 Hz, 2H), 7.29 (d, J = 8.4 Hz, 2H), 6.69 (d, J = 3.6 Hz, 1H), 3.89 (s, 3H), 2.41 (s, 3H). m/z (ES+), [M+H]+ = 382.9.

##### *4.1.22. N-Benzyl-5-(5-bromo-1H-pyrrolo[2,3-b]pyridin-3-yl)-1H-pyrazol-3-amine (**22**)*

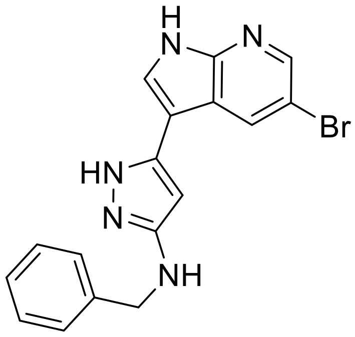


Compound **22** was obtained by the procedure described previously for compound **14**, starting from 5-(5-bromo-1*H*-pyrrolo[2,3-*b*]pyridin-3-yl)-1*H*-pyrazol-3-amine (compound **21**, 229 mg, 0.81 mmol) instead of 5-(5-phenyl-1*H*-pyrrolo[2,3-*b*]pyridin-3-yl)-1*H*-pyrazol-3-amine, benzaldehyde (835 µL, 0.82 mmol) instead of isonicotinaldehyde and $NaBH_3CN$ (77 mg, 1.22 mmol). The crude compound was finally triturated with 5 mL of a mixture of AcOEt/Hexanes (5/95), filtrated and dried under vacuum to afford *N*-benzyl-5-(5-bromo-1*H*-pyrrolo[2,3-*b*]pyridin-3-yl)-1*H*-pyrazol-3-amine (282 mg, 0.77 mmol, 87 % yield) as an off-white solid. $^1H$ NMR (400 MHz, CDCl3) δ 7.98 (d, J = 3.6 Hz, 1H), 7.90 (s, 1H), 7.77 (d, J = 8.4 Hz, 2H), 7.29 (d, J = 8.4 Hz, 2H), 6.69 (d, J = 3.6 Hz, 1H), 3.89 (s, 3H), 2.41 (s, 3H). m/z (ES+), [M+H]+ = 382.9.

##### *4.1.23. N-Benzyl-5-(5-bromo-1-tosyl-1H-pyrrolo[2,3-b]pyridin-3-yl)-1-tosyl-1H-pyrazol-3-amine (**23**)*

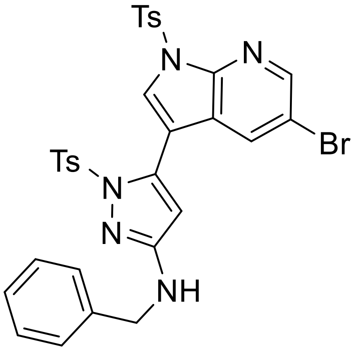


To a solution of *N*-benzyl-5-(5-bromo-1*H*-pyrrolo[2,3-*b*]pyridin-3-yl)-1*H*-pyrazol-3-amine (compound **22**, 260 mg, 0.71 mmol) in dry DMF (2 mL) was slowly added NaH (68 mg, 1.69 mmol, 60% purity) at 0 ∘C under argon. The mixture was stirred at 0°C for 15 min then tosyl chloride (322 mg, 1.69 mmol) was added under argon at 0°C. The mixture was allowed to reach RT overnight. The reaction mixture was diluted with AcOEt (100 mL), washed with water (3 x 30 mL), dried over $Na_2SO_4$, filtrated and evaporated under reduced pressure. The crude product was finally purified by column chromatography ($SiO_2$, AcOEt/Hexanes gradient) to afford *N*-benzyl-5-(5-bromo-1-tosyl-1*H*-pyrrolo[2,3-*b*]pyridin-3-yl)-1-tosyl-1*H*-pyrazol-3-amine (109 mg, 0.16 mmol, 23 % yield) as a yellow solid. $^1H$ NMR (400 MHz, CDCl3) δ 7.98 (d, J = 3.6 Hz, 1H), 7.90 (s, 1H), 7.77 (d, J = 8.4 Hz, 2H), 7.29 (d, J = 8.4 Hz, 2H), 6.69 (d, J = 3.6 Hz, 1H), 3.89 (s, 3H), 2.41 (s, 3H). m/z (ES+), [M+H]+ = 382.9.

##### *4.1.24. (4-(3-(3-(Benzylamino)-1H-pyrazol-5-yl)-1H-pyrrolo[2,3-b]pyridin-5-yl)phenyl)methanol (**24**)*

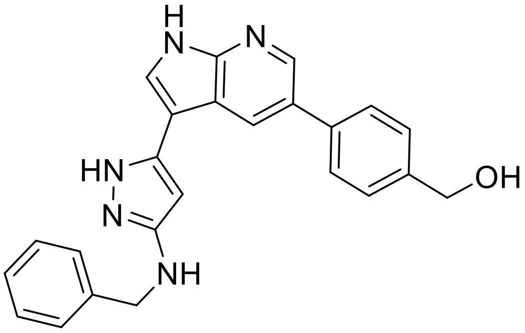


Compound **24** was obtained by the procedure described previously for compound **5**, starting from *N*-benzyl-5-(5-bromo-1-tosyl-1*H*-pyrrolo[2,3-*b*]pyridin-3-yl)-1-tosyl-1*H*-pyrazol-3-amine (compound **23**, 30 mg, 44.0 μmol) instead of 5-bromo-3-(1*H*-pyrazol-5-yl)-1-tosyl-1*H*-pyrrolo[2,3-*b*]pyridine, (4-(hydroxymethyl)phenyl)boronic acid (8.1 mg, 53.3 μmol) instead of phenylboronic acid and $PdCl_2(PPh_3)_2$ (3 mg, 4.4 μmol). The crude product was finally purified by column chromatography (RP C18, water/MeCN gradient) to afford (4-(3-(3-(benzylamino)-1*H*-pyrazol-5-yl)-1*H*-pyrrolo[2,3-

*b*]pyridin-5-yl)phenyl)methanol (3.5 mg, 8.9 µmol, 20 % yield) as a white solid. $^1H$ NMR (400 MHz, CDCl3) δ 7.98 (d, J = 3.6 Hz, 1H), 7.90 (s, 1H), 7.77 (d, J = 8.4 Hz, 2H), 7.29 (d, J = 8.4 Hz, 2H), 6.69 (d, J = 3.6 Hz, 1H), 3.89 (s, 3H), 2.41 (s, 3H). m/z (ES+), [M+H]+ = 382.9.

##### *4.1.25. N-(5-(5-Bromo-1H-pyrrolo[2,3-b]pyridin-3-yl)-1H-pyrazol-3-yl)-2-(4-methoxyphenyl)acetamide (**25**)*

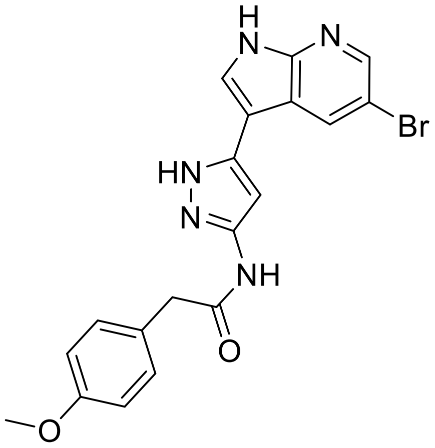


Compound **25** was obtained by the procedure described previously for compound **16**, starting from 5-(5-bromo-1*H*-pyrrolo[2,3-*b*]pyridin-3-yl)-1*H*-pyrazol-3-amine (compound **21**, 30 mg, 0.11 mmol) instead of 5-(5-phenyl-1*H*-pyrrolo[2,3-*b*]pyridin-3-yl)-1*H*-pyrazol-3-amine, 2-(4-methoxyphenyl)acetyl chloride (16.4 µL, 0.11 mmol) instead of acetyl chloride and DIEA (24 µL, 0.14 mmol). The crude product was finally purified by column chromatography ($SiO_2$, AcOEt/MeOH gradient) to afford *N*-(5-(5-bromo-1*H*-pyrrolo[2,3-*b*]pyridin-3-yl)-1*H*-pyrazol-3-yl)-2-(4-methoxyphenyl)acetamide (11 mg, 25.8 µmol, 24 % yield) as a yellow solid. $^1H$ NMR (400 MHz, CDCl3) δ 7.98 (d, J = 3.6 Hz, 1H), 7.90 (s, 1H), 7.77 (d, J = 8.4 Hz, 2H), 7.29 (d, J = 8.4 Hz, 2H), 6.69 (d, J = 3.6 Hz, 1H), 3.89 (s, 3H), 2.41 (s, 3H). m/z (ES+), [M+H]+ = 382.9.

##### *4.1.26. N-(5-(5-(4-(Hydroxymethyl)phenyl)-1H-pyrrolo[2,3-b]pyridin-3-yl)-1H-pyrazol-3-yl)-2-(4-methoxyphenyl)acetamide (**26**)*

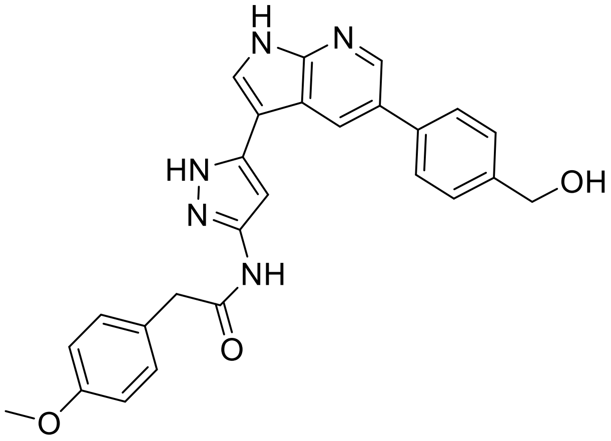

Compound **26** was obtained by the procedure described previously for compound **5**, starting from *N*-(5-(5-bromo-1*H*-pyrrolo[2,3-*b*]pyridin-3-yl)-1*H*-pyrazol-3-yl)-2-(4-methoxyphenyl)acetamide (compound **25**, 11 mg, 25.8 µmol) instead of 5-bromo-3-(1*H*-pyrazol-5-yl)-1-tosyl-1*H*-pyrrolo[2,3-*b*]pyridine, (4-(hydroxymethyl)phenyl)boronic acid (4.3 mg, 28.4 µmol) instead of phenylboronic acid and $PdCl_2(PPh_3)_2$ (1 mg, 1.4 µmol). The crude product was finally purified by column chromatography (RP C18, water/MeCN gradient) to afford *N*-(5-(5-(4-(hydroxymethyl)phenyl)-1*H*-pyrrolo[2,3-*b*]pyridin-3-yl)-1*H*-pyrazol-3-yl)-2-(4-methoxyphenyl)acetamide (7 mg, 15.5 µmol, 63 % yield) as an off-white solid. $^1H$ NMR (400 MHz, CDCl3) δ 7.98 (d, J = 3.6 Hz, 1H), 7.90 (s, 1H), 7.77 (d, J = 8.4 Hz, 2H), 7.29 (d, J = 8.4 Hz, 2H), 6.69 (d, J = 3.6 Hz, 1H), 3.89 (s, 3H), 2.41 (s, 3H). m/z (ES+), [M+H]+ = 382.9.

##### *4.1.27. (4-(3-(3-Amino-1H-pyrazol-5-yl)-1H-pyrrolo[2,3-b]pyridin-5-yl)phenyl)methanol (**27**)*

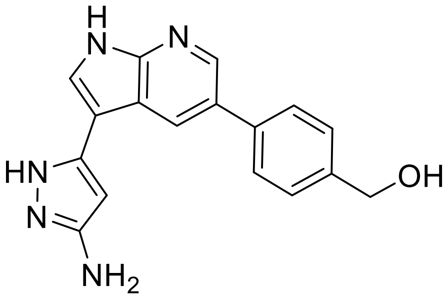


Compound **27** was obtained by the procedure described previously for compound **5**, starting from 5-(5-bromo-1*H*-pyrrolo[2,3-*b*]pyridin-3-yl)-1*H*-pyrazol-3-amine (compound **21**, 30 mg, 108.0 µmol) instead of 5-bromo-3-(1*H*-pyrazol-5-yl)-1-tosyl-1*H*-pyrrolo[2,3-*b*]pyridine, (4-(hydroxymethyl)phenyl)boronic acid (18 mg, 118.8 µmol) instead of phenylboronic acid and $PdCl_2(PPh_3)_2$ (3 mg, 4.3 µmol). The crude product was finally purified by column chromatography ($SiO_2$, AcOEt/MeOH gradient) to afford (4-(3-(3-amino-1*H*-pyrazol-5-yl)-1*H*-pyrrolo[2,3-*b*]pyridin-5-yl)phenyl)methanol (12 mg, 39.3 µmol, 36 % yield) as a yellow solid. $^1H$ NMR (400 MHz, CDCl3) δ 7.98 (d, J = 3.6 Hz, 1H), 7.90 (s, 1H), 7.77 (d, J = 8.4 Hz, 2H), 7.29 (d, J = 8.4 Hz, 2H), 6.69 (d, J = 3.6 Hz, 1H), 3.89 (s, 3H), 2.41 (s, 3H). m/z (ES+), [M+H]+ = 382.9.

##### *4.1.28. 2-(Benzyloxy)-N-(5-(5-(4-(hydroxymethyl)phenyl)-1H-pyrrolo[2,3-b]pyridin-3-yl)-1H-pyrazol-3-yl)acetamide (**28**)*

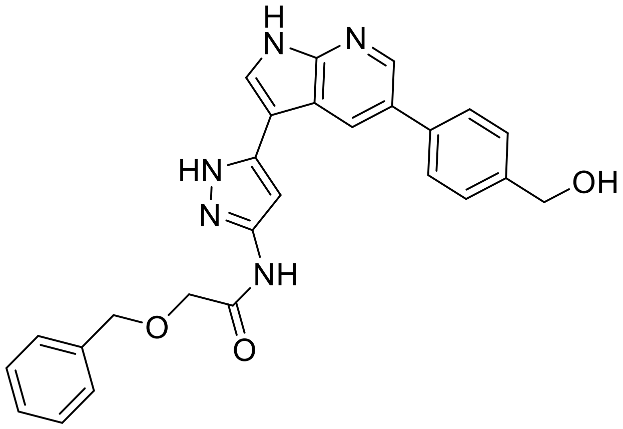

Compound **28** was obtained by the procedure described previously for compound **16**, starting from (4-(3-(3-amino-1*H*-pyrazol-5-yl)-1*H*-pyrrolo[2,3-*b*]pyridin-5-yl)phenyl)methanol (compound **27**, 10 mg, 32.8 µmol) instead of 5-(5-phenyl-1*H*-pyrrolo[2,3-*b*]pyridin-3-yl)-1*H*-pyrazol-3-amine, 2-(benzyloxy)acetyl chloride (5.6 µL, 36.1 µmol) instead of acetyl chloride and DIEA (6.7 µL, 39.3 µmol). The crude product was purified by column chromatography (RP C18, water/MeCN gradient) to afford 2-(benzyloxy)-*N*-(5-(5-(4-(hydroxymethyl)phenyl)-1*H*-pyrrolo[2,3-*b*]pyridin-3-yl)-1*H*-pyrazol-3-yl)acetamide (2 mg, 4.4 µmol, 13 % yield) as an off-white solid. $^1H$ NMR (400 MHz, CDCl3) δ 7.98 (d, J = 3.6 Hz, 1H), 7.90 (s, 1H), 7.77 (d, J = 8.4 Hz, 2H), 7.29 (d, J = 8.4 Hz, 2H), 6.69 (d, J = 3.6 Hz, 1H), 3.89 (s, 3H), 2.41 (s, 3H). m/z (ES+), [M+H]+ = 382.9.

##### *4.1.29. N-(5-(5-(4-(Hydroxymethyl)phenyl)-1H-pyrrolo[2,3-b]pyridin-3-yl)-1H-pyrazol-3-yl)methanesulfonamide (**29**)*

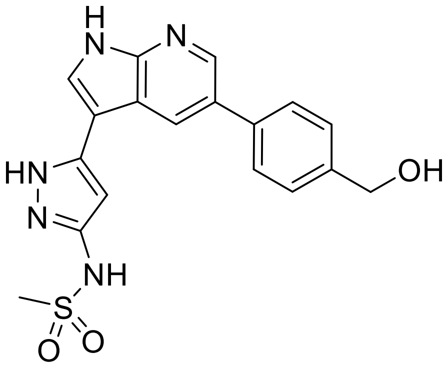


To a solution of (4-(3-(3-amino-1*H*-pyrazol-5-yl)-1*H*-pyrrolo[2,3-*b*]pyridin-5-yl)phenyl)methanol (compound **27**, 10 mg, 32.7 µmol) in dry THF (1 mL) was added at RT under argon, methanesulfonyl chloride (2.8 µL, 36.0 µmol) and DIEA (6.8 µL, 39.5 µmol). The solution was stirred at RT for 2 h, then poured into AcOEt (60 mL), washed with water (3 x 20 mL), dried over $Na_2SO_4$, filtrated and evaporated under reduced pressure. The crude product was purified by column chromatography (RP C18, water/MeCN gradient) to afford *N*-(5-(5-(4-(hydroxymethyl)phenyl)-1*H*-pyrrolo[2,3-*b*]pyridin-3-yl)-1*H*-pyrazol-3-yl)methanesulfonamide (2 mg, 5.2 µmol, 16 % yield) as a yellow solid. $^1H$ NMR (400 MHz, CDCl3) δ 7.98 (d, J = 3.6 Hz, 1H), 7.90 (s, 1H), 7.77 (d, J = 8.4 Hz, 2H), 7.29 (d, J = 8.4 Hz, 2H), 6.69 (d, J = 3.6 Hz, 1H), 3.89 (s, 3H), 2.41 (s, 3H). m/z (ES+), [M+H]+ = 382.9.

##### *4.1.30. N-(5-(5-(4-(Hydroxymethyl)phenyl)-1H-pyrrolo[2,3-b]pyridin-3-yl)-1H-pyrazol-3-yl)-3-phenylpropanamide (**30**)*

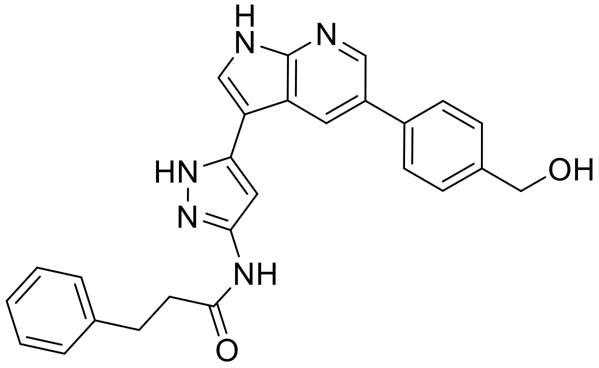



3-Phenylpropanoic acid (6.4 mg, 42.7 µmol) was dissolved in $SOCl_2$ (1 mL) under argon. The solution was heated at reflux for 2 h. The solvent was removed under reduced pressure and then dry DMA (1 mL) was added under argon, followed by (4-(3-(3-amino-1*H*-pyrazol-5-yl)-1*H*-pyrrolo[2,3-*b*]pyridin-5-yl)phenyl)methanol (compound **27**, 10 mg, 32.7 µmol) and DIEA (7.9 µL, 45.8 µmol). The solution was stirred at RT overnight. The mixture was poured into AcOEt (60 mL), washed with water (4 x 20 mL), dried over $Na_2SO_4$, filtrated and evaporated under reduced pressure. The crude product was purified by column chromatography (RP C18, water/MeCN gradient) to afford *N*-(5-(5-(4-(Hydroxymethyl)phenyl)-1*H*-pyrrolo[2,3-*b*]pyridin-3-yl)-1*H*-pyrazol-3-yl)-3-phenylpropanamide (4 mg, 9.1 µmol, 28 % yield) as an off-white solid. $^1H$ NMR (400 MHz, CDCl3) δ 7.98 (d, J = 3.6 Hz, 1H), 7.90 (s, 1H), 7.77 (d, J = 8.4 Hz, 2H), 7.29 (d, J = 8.4 Hz, 2H), 6.69 (d, J = 3.6 Hz, 1H), 3.89 (s, 3H), 2.41 (s, 3H). m/z (ES+), [M+H]+ = 382.9.

##### *4.1.31. 2-(4-Fluorophenyl)-N-(5-(5-(4-(hydroxymethyl)phenyl)-1H-pyrrolo[2,3-b]pyridin-3-yl)-1H-pyrazol-3-yl)acetamide (**31**)*

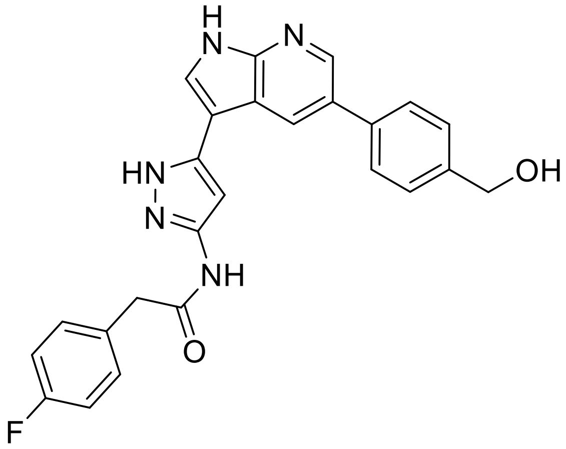



Compound **31** was obtained by the procedure described previously for compound **30**, starting from 2-(4-fluorophenyl)acetic acid (6.6 mg, 42.9 µmol) instead of 3-phenylpropanoic acid. The crude product was purified by column chromatography (RP C18, water/MeCN gradient) to afford 2-(4-fluorophenyl)-*N*-(5-(5-(4-(hydroxymethyl)phenyl)-1*H*-pyrrolo[2,3-*b*]pyridin-3-yl)-1*H*-pyrazol-3-yl)acetamide (5 mg, 11.3 µmol, 36 % yield) as a white solid. $^1H$ NMR (400 MHz, CDCl3) δ 7.98 (d, J = 3.6 Hz, 1H), 7.90 (s, 1H), 7.77 (d, J = 8.4 Hz, 2H), 7.29 (d, J = 8.4 Hz, 2H), 6.69 (d, J = 3.6 Hz, 1H), 3.89 (s, 3H), 2.41 (s, 3H). m/z (ES+), [M+H]+ = 382.9.

##### *4.1.32. N-(5-(5-(4-(Hydroxymethyl)phenyl)-1H-pyrrolo[2,3-b]pyridin-3-yl)-1H-pyrazol-3-yl)-2-(2-methoxyphenyl)acetamide (**32**)*

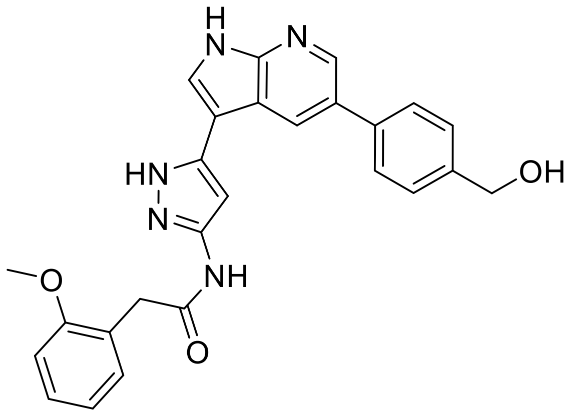


Compound **32** was obtained by the procedure described previously for compound **30**, starting from 2-(2-methoxyphenyl)acetic acid (7.1 mg, 42.9 µmol) instead of 3-phenylpropanoic acid. The crude product was purified by column chromatography (RP C18, water/MeCN gradient) to afford *N*-(5-(5-(4-(hydroxymethyl)phenyl)-1*H*-pyrrolo[2,3-*b*]pyridin-3-yl)-1*H*-pyrazol-3-yl)-2-(2-methoxyphenyl)acetamide (4 mg, 8.8 µmol, 27 % yield) as a white solid. $^1H$ NMR (400 MHz, CDCl3) δ 7.98 (d, J = 3.6 Hz, 1H), 7.90 (s, 1H), 7.77 (d, J = 8.4 Hz, 2H), 7.29 (d, J = 8.4 Hz, 2H), 6.69 (d, J = 3.6 Hz, 1H), 3.89 (s, 3H), 2.41 (s, 3H). m/z (ES+), [M+H]+ = 382.9.

##### *4.1.33. N-(5-(5-(4-(Hydroxymethyl)phenyl)-1H-pyrrolo[2,3-b]pyridin-3-yl)-1H-pyrazol-3-yl)-3-(4-methoxyphenyl)propanamide (**33**)*

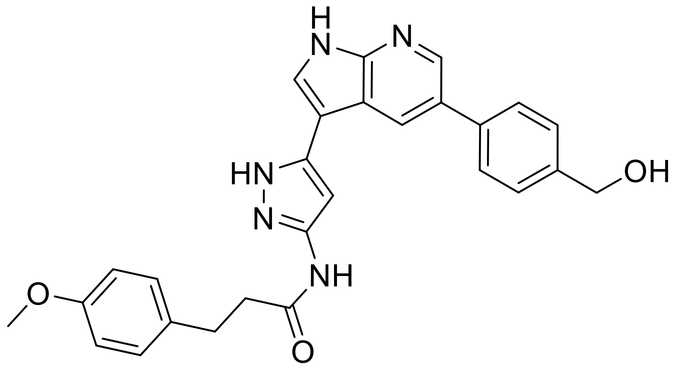


Compound **33** was obtained by the procedure described previously for compound **30**, starting from 3-(4-methoxyphenyl)propanoic acid (7.7 mg, 42.9 µmol) instead of 3-phenylpropanoic acid. The crude product was purified by column chromatography (RP C18, water/MeCN gradient) to afford *N*-(5-(5-(4-(hydroxymethyl)phenyl)-1*H*-pyrrolo[2,3-*b*]pyridin-3-yl)-1*H*-pyrazol-3-yl)-3-(4-methoxyphenyl)propanamide (5 mg, 10.7 µmol, 33 % yield) as a white solid. $^1H$ NMR (400 MHz, CDCl3) δ 7.98 (d, J = 3.6 Hz, 1H), 7.90 (s, 1H), 7.77 (d, J = 8.4 Hz, 2H), 7.29 (d, J = 8.4 Hz, 2H), 6.69 (d, J = 3.6 Hz, 1H), 3.89 (s, 3H), 2.41 (s, 3H). m/z (ES+), [M+H]+ = 382.9.

##### *4.1.34. 3-(3,4-Difluorophenyl)-N-(5-(5-(4-(hydroxymethyl)phenyl)-1H-pyrrolo[2,3-b]pyridin-3-yl)-1H-pyrazol-3-yl)propanamide (**34**)*

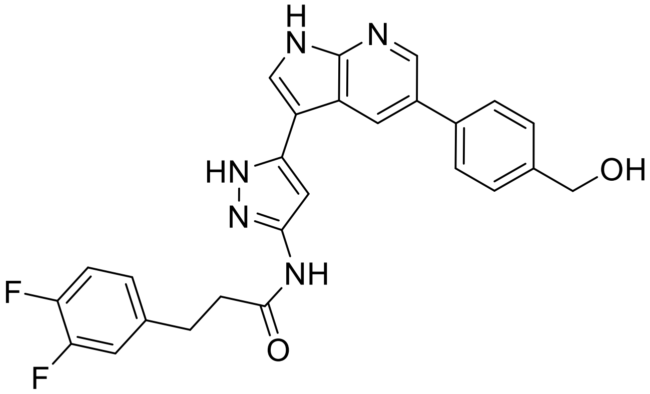


Compound **34** was obtained by the procedure described previously for compound **30**, starting from 3-(3,4-difluorophenyl)propanoic acid (8.0 mg, 42.9 µmol) instead of 3-phenylpropanoic acid. The crude product was purified by column chromatography (RP C18, water/MeCN gradient) to afford 3-(3,4-difluorophenyl)-*N*-(5-(5-(4-(hydroxymethyl)phenyl)-1*H*-pyrrolo[2,3-*b*]pyridin-3-yl)-1*H*-pyrazol-3-yl)propanamide (4.8 mg, 10.1 µmol, 31 % yield) as a white solid. $^1H$ NMR (400 MHz, CDCl3) δ 7.98 (d, J = 3.6 Hz, 1H), 7.90 (s, 1H), 7.77 (d, J = 8.4 Hz, 2H), 7.29 (d, J = 8.4 Hz, 2H), 6.69 (d, J = 3.6 Hz, 1H), 3.89 (s, 3H), 2.41 (s, 3H). m/z (ES+), [M+H]+ = 382.9.

##### *4.1.35. N-(5-(5-Bromo-1H-pyrrolo[2,3-b]pyridin-3-yl)-1H-pyrazol-3-yl)acetamide (**35**)*

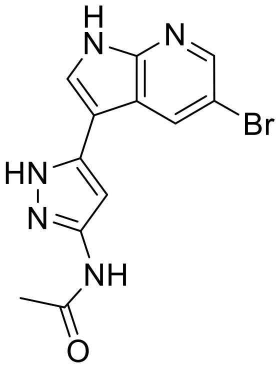


To a solution of 5-(5-bromo-1*H*-pyrrolo[2,3-*b*]pyridin-3-yl)-1*H*-pyrazol-3-amine (compound **21**, 30 mg, 107.9 µmol) in dry THF (1 mL) was added at 0°C under argon, acetyl chloride (8.4 µL, 119 µmol) and DIEA (22.3 µL, 129 µmol). The reaction solution was stirred at RT for 2 h, then poured into AcOEt (60 mL), washed with water (3 x 20 mL), dried over $Na_2SO_4$, filtrated and evaporated under reduced pressure. The crude product was finally purified by column chromatography ($SiO_2$, AcOEt/MeOH gradient) to afford *N*-(5-(5-Bromo-1*H*-pyrrolo[2,3-*b*]pyridin-3-yl)-1*H*-pyrazol-3-yl)acetamide (13 mg, 40.6 µmol, 38 % yield) as a white solid. $^1H$ NMR (400 MHz, CDCl3) δ 7.98 (d, J = 3.6 Hz, 1H), 7.90 (s, 1H), 7.77 (d, J = 8.4 Hz, 2H), 7.29 (d, J = 8.4 Hz, 2H), 6.69 (d, J = 3.6 Hz, 1H), 3.89 (s, 3H), 2.41 (s, 3H). m/z (ES+), [M+H]+ = 382.9.

##### *4.1.36. N-(5-(5-(4-(Hydroxymethyl)phenyl)-1H-pyrrolo[2,3-b]pyridin-3-yl)-1H-pyrazol-3-yl)acetamide (**36**)*

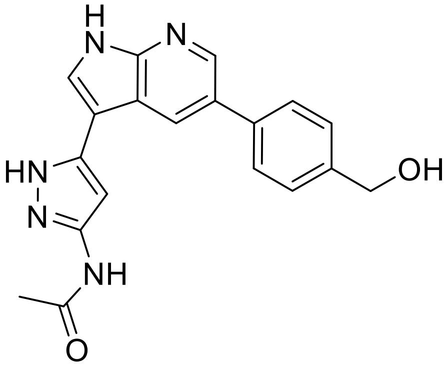


Compound **36** was obtained by the procedure described previously for compound **5**, starting from *N*-(5-(5-bromo-1*H*-pyrrolo[2,3-*b*]pyridin-3-yl)-1*H*-pyrazol-3-yl)acetamide (compound **35**, 13 mg, 40.6 µmol) instead of 5-bromo-3-(1*H*-pyrazol-5-yl)-1-tosyl-1*H*-pyrrolo[2,3-*b*]pyridine, (4-(hydroxymethyl)phenyl)boronic acid (6.8 mg, 44.7 µmol) instead of phenylboronic acid and $PdCl_2(PPh_3)_2$ (1.3 mg, 1.8 µmol). The crude product was finally purified by column chromatography (RP C18, water/MeCN gradient) to afford *N*-(5-(5-(4-(hydroxymethyl)phenyl)-1*H*-pyrrolo[2,3-*b*]pyridin-3-yl)-1*H*-pyrazol-3-yl)acetamide (8 mg, 23.1 µmol, 57 % yield) as a white solid. $^1H$ NMR (400 MHz, CDCl3) δ 7.98 (d, J = 3.6 Hz, 1H), 7.90 (s, 1H), 7.77 (d, J = 8.4 Hz, 2H), 7.29 (d, J = 8.4 Hz, 2H), 6.69 (d, J = 3.6 Hz, 1H), 3.89 (s, 3H), 2.41 (s, 3H). m/z (ES+), [M+H]+ = 382.9.

##### *4.1.37. N-(5-(5-(4-(Methoxymethoxy)phenyl)-1H-pyrrolo[2,3-b]pyridin-3-yl)-1H-pyrazol-3-yl)acetamide (**37**)*

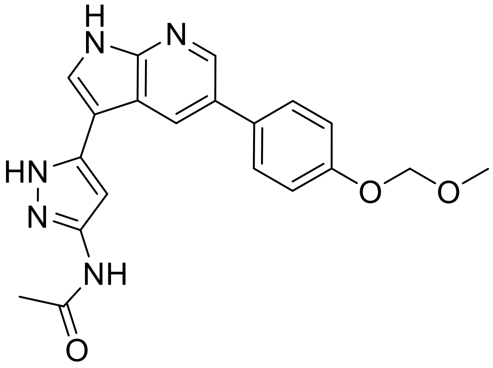


Compound **37** was obtained by the procedure described previously for compound **5**, starting from *N*-(5-(5-bromo-1*H*-pyrrolo[2,3-*b*]pyridin-3-yl)-1*H*-pyrazol-3-yl)acetamide (compound **35**, 10 mg, 31.2 µmol) instead of 5-bromo-3-(1*H*-pyrazol-5-yl)-1-tosyl-1*H*-pyrrolo[2,3-*b*]pyridine, 2-(4-(methoxymethoxy)phenyl)-4,4,5,5-tetramethyl-1,3,2-dioxaborolane (9 mg, 34.1 µmol) instead of phenylboronic acid and $PdCl_2(PPh_3)_2$ (1 mg, 1.4 µmol). The crude product was finally purified by column chromatography (RP C18, water/MeCN gradient) to afford *N*-(5-(5-(4-(methoxymethoxy)phenyl)-1*H*-pyrrolo[2,3-*b*]pyridin-3-yl)-1*H*-pyrazol-3-yl)acetamide (7 mg, 18.6 µmol, 60 % yield) as an off-white solid. $^1H$ NMR (400 MHz, CDCl3) δ 7.98 (d, J = 3.6 Hz, 1H), 7.90 (s, 1H), 7.77 (d, J = 8.4 Hz, 2H), 7.29 (d, J = 8.4 Hz, 2H), 6.69 (d, J = 3.6 Hz, 1H), 3.89 (s, 3H), 2.41 (s, 3H). m/z (ES+), [M+H]+ = 382.9.

##### *4.1.38. N-(5-(5-(3-(3-Hydroxypropyl)phenyl)-1H-pyrrolo[2,3-b]pyridin-3-yl)-1H-pyrazol-3-yl)acetamide (**38**)*

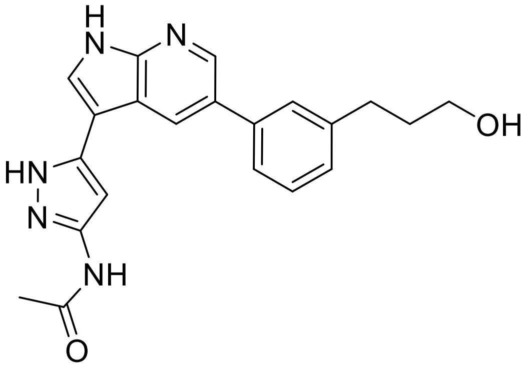


Compound **38** was obtained by the procedure described previously for compound **5**, starting from *N*-(5-(5-bromo-1*H*-pyrrolo[2,3-*b*]pyridin-3-yl)-1*H*-pyrazol-3-yl)acetamide (compound **35**, 10 mg, 31.2 μmol) instead of 5-bromo-3-(1*H*-pyrazol-5-yl)-1-tosyl-1*H*-pyrrolo[2,3-*b*]pyridine, (3-(3-hydroxypropyl)phenyl)boronic acid (6.2 mg, 34.1 μmol) instead of phenylboronic acid and $PdCl_2(PPh_3)_2$ (1 mg, 1.4 μmol). The crude product was finally purified by column chromatography (RP C18, water/MeCN gradient) to afford *N*-(5-(5-(3-(3-hydroxypropyl)phenyl)-1*H*-pyrrolo[2,3-*b*]pyridin-3-yl)-1*H*-pyrazol-3-yl)acetamide (5 mg, 13.3 μmol, 42 % yield) as a white solid. $^1H$ NMR (400 MHz, CDCl3) δ 7.98 (d, J = 3.6 Hz, 1H), 7.90 (s, 1H), 7.77 (d, J = 8.4 Hz, 2H), 7.29 (d, J = 8.4 Hz, 2H), 6.69 (d, J = 3.6 Hz, 1H), 3.89 (s, 3H), 2.41 (s, 3H). m/z (ES+), [M+H]+ = 382.9.

##### *4.1.39. N-(5-(5-(6-(Benzyloxy)pyridin-3-yl)-1H-pyrrolo[2,3-b]pyridin-3-yl)-1H-pyrazol-3-yl)acetamide (**39**)*

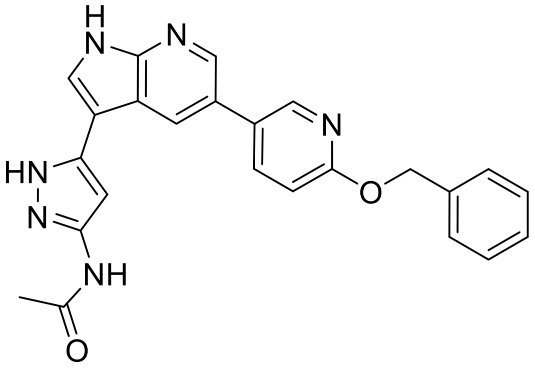


Compound **39** was obtained by the procedure described previously for compound **5**, starting from *N*-(5-(5-bromo-1*H*-pyrrolo[2,3-*b*]pyridin-3-yl)-1*H*-pyrazol-3-yl)acetamide (compound **35**, 30 mg, 93.8 μmol) instead of 5-bromo-3-(1*H*-pyrazol-5-yl)-1-tosyl-1*H*-pyrrolo[2,3-*b*]pyridine, (6-(benzyloxy)pyridin-3-yl)boronic acid (23.6 mg, 103 μmol) instead of phenylboronic acid and $PdCl_2(PPh_3)_2$ (3 mg, 4.3 μmol). The crude product was finally purified by column chromatography (RP C18, water/MeCN gradient) to afford *N*-(5-(5-(6-(benzyloxy)pyridin-3-yl)-1*H*-pyrrolo[2,3-*b*]pyridin-3-yl)-1*H*-pyrazol-3-yl)acetamide (20 mg, 47.2 μmol, 50 % yield) as a white solid. $^1H$ NMR (400 MHz, CDCl3) δ 7.98 (d, J = 3.6 Hz, 1H), 7.90 (s, 1H), 7.77 (d, J = 8.4 Hz, 2H), 7.29 (d, J = 8.4 Hz, 2H), 6.69 (d, J = 3.6 Hz, 1H), 3.89 (s, 3H), 2.41 (s, 3H). m/z (ES+), [M+H]+ = 382.9.

##### *4.1.40. N-(5-(5-(6-Oxo-1,6-dihydropyridin-3-yl)-1H-pyrrolo[2,3-b]pyridin-3-yl)-1H-pyrazol-3-yl)acetamide (**40**)*

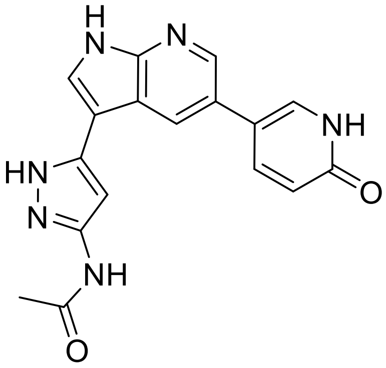


To a solution of *N*-(5-(5-(6-(benzyloxy)pyridin-3-yl)-1*H*-pyrrolo[2,3-*b*]pyridin-3-yl)-1*H*-pyrazol-3-yl)acetamide (compound **39**, 15 mg, 35.4 µmol) dissolved in MeOH (100 mL) was added $Pd(OH)_2$ 20 wt. % on carbon (2 mg). The mixture was stirred at RT under 20 bars of $H_2$ for 72 h. Then the reaction mixture was filtrated a Celite pad, the cake was rinsed with MeOH (30 mL) and the filtrate was evaporated under reduced pressure. The crude compound was finally purified by column chromatography (RP C18, water/MeCN gradient) to afford *N*-(5-(5-(6-oxo-1,6-dihydropyridin-3-yl)-1*H*-pyrrolo[2,3-*b*]pyridin-3-yl)-1*H*-pyrazol-3-yl)acetamide (1 mg, 3.0 µmol, 8 % yield) as a yellow solid. $^1H$ NMR (400 MHz, CDCl3) δ 7.98 (d, J = 3.6 Hz, 1H), 7.90 (s, 1H), 7.77 (d, J = 8.4 Hz, 2H), 7.29 (d, J = 8.4 Hz, 2H), 6.69 (d, J = 3.6 Hz, 1H), 3.89 (s, 3H), 2.41 (s, 3H). m/z (ES+), [M+H]+ = 382.9.

##### *4.1.41. 2-Chloro-N-(5-(5-(4-(hydroxymethyl)phenyl)-1H-pyrrolo[2,3-b]pyridin-3-yl)-1H-pyrazol-3-yl)acetamide (**41**)*

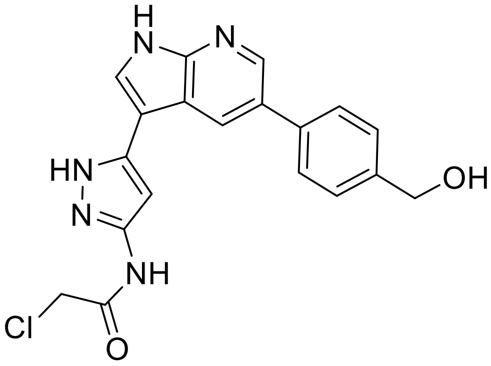


Compound **41** was obtained by the procedure described previously for compound **16**, starting from (4-(3-(3-amino-1*H*-pyrazol-5-yl)-1*H*-pyrrolo[2,3-*b*]pyridin-5-yl)phenyl)methanol (compound **27**, 100 mg, 328 µmol) instead of 5-(5-phenyl-1*H*-pyrrolo[2,3-*b*]pyridin-3-yl)-1*H*-pyrazol-3-amine, chloroacetyl chloride (29 µL, 361 µmol) instead of acetyl chloride and DIEA (68 µL, 393 µmol). The crude product was purified by column chromatography ($SiO_2$, AcOEt/MeOH gradient) to afford 2-chloro-*N*-(5-(5-(4-(hydroxymethyl)phenyl)-1*H*-pyrrolo[2,3-*b*]pyridin-3-yl)-1*H*-pyrazol-3-yl)acetamide (25 mg, 65.6 µmol, 20 % yield) as a yellow solid. $^1H$ NMR (400 MHz, CDCl3) δ 7.98 (d, J = 3.6 Hz, 1H), 7.90 (s, 1H), 7.77 (d, J = 8.4 Hz, 2H), 7.29 (d, J = 8.4 Hz, 2H), 6.69 (d, J = 3.6 Hz, 1H), 3.89 (s, 3H), 2.41 (s, 3H). m/z (ES+), [M+H]+ = 382.9.

##### *4.1.42. N-(5-(5-(4-(Hydroxymethyl)phenyl)-1H-pyrrolo[2,3-b]pyridin-3-yl)-1H-pyrazol-3-yl)-2-(4-phenylpiperazin-1-yl)acetamide (**42**)*

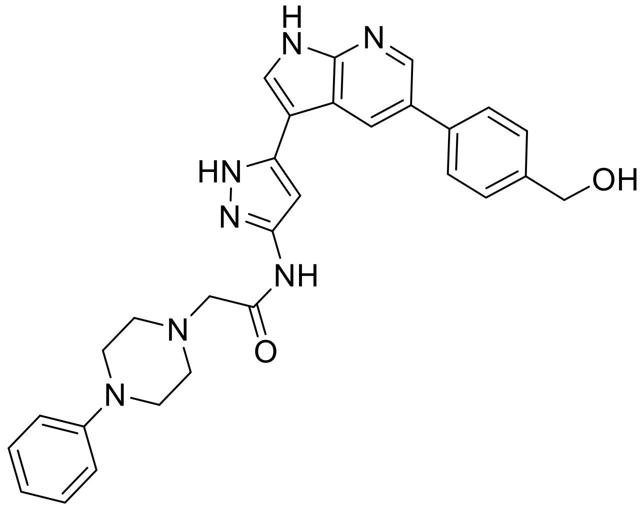


To a solution of 2-chloro-*N*-(5-(5-(4-(hydroxymethyl)phenyl)-1*H*-pyrrolo[2,3-*b*]pyridin-3-yl)-1*H*-pyrazol-3-yl)acetamide (compound **41**, 20 mg, 52.5 µmol) dissolved in dry MeCN (3 mL) was added 1-phenylpiperazine (8.8 µL, 57.8 µmol) and potassium iodide (4.3 mg, 25.6 µmol) under argon. The mixture was stirred at 100°C under microwaves for 15 min. The solvent was removed under reduced pressure and the crude mixture was directly purified by column chromatography (RP C18, water/MeCN gradient) to afford *N*-(5-(5-(4-(hydroxymethyl)phenyl)-1*H*-pyrrolo[2,3-*b*]pyridin-3-yl)-1*H*-pyrazol-3-yl)-2-(4-phenylpiperazin-1-yl)acetamide (8 mg, 18.2 µmol, 34 % yield) as a white solid. $^1H$ NMR (400 MHz, CDCl3) δ 7.98 (d, J = 3.6 Hz, 1H), 7.90 (s, 1H), 7.77 (d, J = 8.4 Hz, 2H), 7.29 (d, J = 8.4 Hz, 2H), 6.69 (d, J = 3.6 Hz, 1H), 3.89 (s, 3H), 2.41 (s, 3H). m/z (ES+), [M+H]+ = 382.9.

##### *4.1.43. N-(5-(5-(4-(Hydroxymethyl)phenyl)-1H-pyrrolo[2,3-b]pyridin-3-yl)-1H-pyrazol-3-yl)-2-morpholinoacetamide (**43**)*

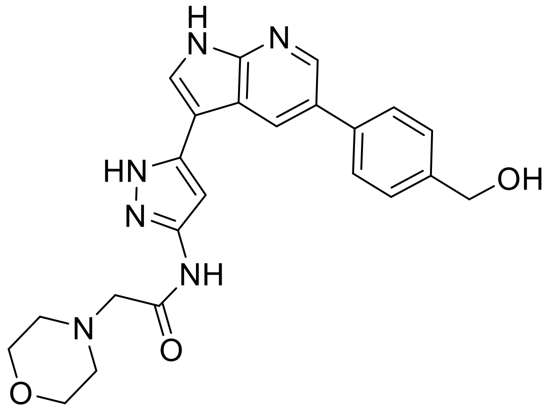


Compound **43** was obtained by the procedure described previously for compound **42**, starting from morpholine (5 µL, 57.7 µmol) instead of 1-phenylpiperazine. The crude product was directly purified by column chromatography (RP C18, water/MeCN gradient) to afford *N*-(5-(5-(4-

(hydroxymethyl)phenyl)-1*H*-pyrrolo[2,3-*b*]pyridin-3-yl)-1*H*-pyrazol-3-yl)-2-morpholinoacetamide (7.8 mg, 18.1 µmol, 35 % yield) as a yellow solid. $^1$H NMR (400 MHz, CDCl3) δ 7.98 (d, J = 3.6 Hz, 1H), 7.90 (s, 1H), 7.77 (d, J = 8.4 Hz, 2H), 7.29 (d, J = 8.4 Hz, 2H), 6.69 (d, J = 3.6 Hz, 1H), 3.89 (s, 3H), 2.41 (s, 3H). m/z (ES+), [M+H]+ = 382.9.

##### *4.1.44. 2-((3-Fluorobenzyl)amino)-N-(5-(5-(4-(hydroxymethyl)phenyl)-1H-pyrrolo[2,3-b]pyridin-3-yl)-1H-pyrazol-3-yl)acetamide (**44**)*

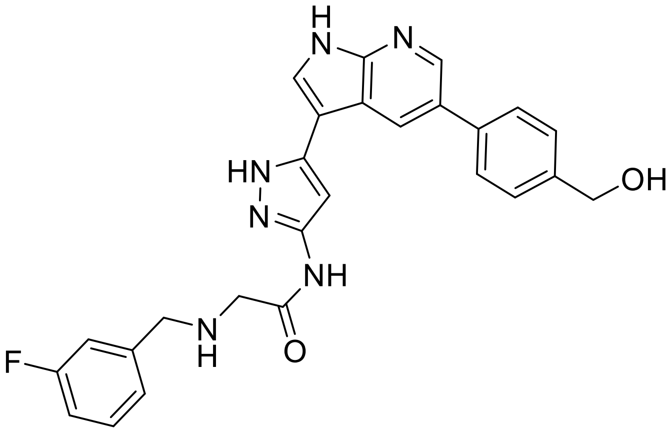


Compound **44** was obtained by the procedure described previously for compound **42**, starting from (3-fluorophenyl)methanamine (6.6 µL, 57.7 µmol) instead of 1-phenylpiperazine. The crude product was directly purified by column chromatography (RP C18, water/MeCN gradient) to afford 2-((3-fluorobenzyl)amino)-*N*-(5-(5-(4-(hydroxymethyl)phenyl)-1*H*-pyrrolo[2,3-*b*]pyridin-3-yl)-1*H*-pyrazol-3-yl)acetamide (4.8 mg, 10.2 µmol, 19 % yield) as an off-white solid. $^1$H NMR (400 MHz, CDCl3) δ 7.98 (d, J = 3.6 Hz, 1H), 7.90 (s, 1H), 7.77 (d, J = 8.4 Hz, 2H), 7.29 (d, J = 8.4 Hz, 2H), 6.69 (d, J = 3.6 Hz, 1H), 3.89 (s, 3H), 2.41 (s, 3H). m/z (ES+), [M+H]+ = 382.9.

##### *4.1.45. N-(5-(5-(4-(Hydroxymethyl)phenyl)-1H-pyrrolo[2,3-b]pyridin-3-yl)-1H-pyrazol-3-yl)-2-(4-hydroxypiperidin-1-yl)acetamide (**45**)*

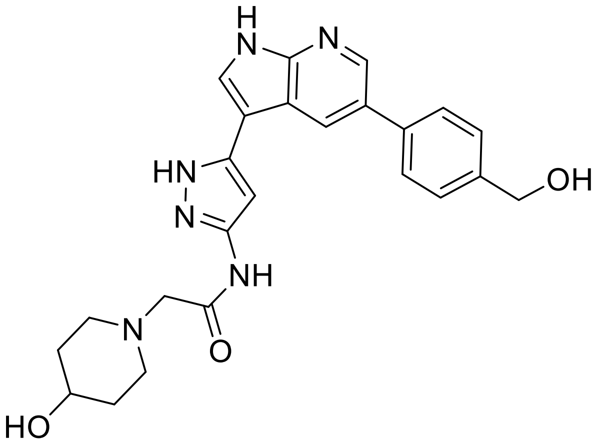


Compound **45** was obtained by the procedure described previously for compound **42**, starting from piperidin-4-ol (5.8 mg, 57.7 µmol) instead of 1-phenylpiperazine. The crude product was directly purified by column chromatography (RP C18, water/MeCN gradient) to afford *N*-(5-(5-(4-(hydroxymethyl)phenyl)-1*H*-pyrrolo[2,3-*b*]pyridin-3-yl)-1*H*-pyrazol-3-yl)-2-(4-hydroxypiperidin-1-yl)acetamide (6.2 mg, 13.9 µmol, 27 % yield) as an off-white solid. $^1H$ NMR (400 MHz, CDCl3) δ 7.98 (d, J = 3.6 Hz, 1H), 7.90 (s, 1H), 7.77 (d, J = 8.4 Hz, 2H), 7.29 (d, J = 8.4 Hz, 2H), 6.69 (d, J = 3.6 Hz, 1H), 3.89 (s, 3H), 2.41 (s, 3H). m/z (ES+), [M+H]+ = 382.9.

##### *4.1.46. N-(5-(5-(4-(Hydroxymethyl)phenyl)-1H-pyrrolo[2,3-b]pyridin-3-yl)-1H-pyrazol-3-yl)-2-(pyrrolidin-1-yl)acetamide (**46**)*

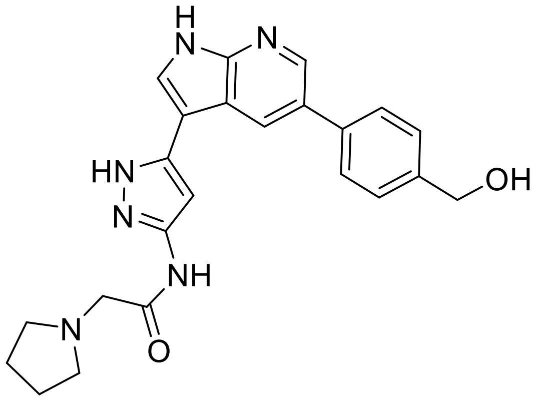


Compound **46** was obtained by the procedure described previously for compound **42**, starting from pyrrolidine (6 µL, 57.7 µmol) instead of 1-phenylpiperazine. The crude product was directly purified by column chromatography (RP C18, water/MeCN gradient) to afford *N*-(5-(5-(4-(hydroxymethyl)phenyl)-1*H*-pyrrolo[2,3-*b*]pyridin-3-yl)-1*H*-pyrazol-3-yl)-2-(pyrrolidin-1-yl)acetamide (6.8 mg, 16.3 µmol, 31 % yield) as an off-white solid. $^1H$ NMR (400 MHz, CDCl3) δ 7.98 (d, J = 3.6 Hz, 1H), 7.90 (s, 1H), 7.77 (d, J = 8.4 Hz, 2H), 7.29 (d, J = 8.4 Hz, 2H), 6.69 (d, J = 3.6 Hz, 1H), 3.89 (s, 3H), 2.41 (s, 3H). m/z (ES+), [M+H]+ = 382.9.
